# ROOTS: Reasoning Over Ontological Triples for Summarization of Entity-based Curation Activity for the Comparative Toxicogenomics Database

**DOI:** 10.64898/2026.12.11.772282

**Authors:** Sanjana Cheerla, Allan Peter Davis, Thomas C. Wiegers, Steffen Heber, Carolyn J. Mattingly, Kemafor Anyanwu, Munindar P. Singh

## Abstract

**Objective:** To assist biomedical researchers and practitioners who rely on the Comparative Toxicogenomics Database (CTD) to explore specific chemicals, genes, phenotypes, and diseases for their individual use cases, triaging relevant biological data, and making informed decisions based on summarized evidence, we present Roots. Roots aims to improve the accuracy of and confidence in LLM-generated summaries by providing traceable supporting evidence and reducing hallucinations through a neurosymbolic approach that balances Large Language Model (LLM)-based generation with Knowledge Graph (KG) symbolic verification.

**Methods:** Roots is a five-stage, training-free pipeline. (1) Construct a KG using CTD data. (2) Construct entity-centric subgraphs, rank KG data by importance, and encode the subgraph topological structure to generate biomedical summaries via structured chain-of-thought prompting for domain-expert and general-public audiences. (3) Verify each summary claim against the KG using Scallop logic. (4) Evaluate summaries using structural, readability, and semantic coherence metrics. (5) Compute Correctness Score (CS) and Quality Score (QS) to grade the summaries and iteratively refine summaries until CS and QS are satisfied or three iterations are reached.

**Results:** We evaluated Roots using three LLMs (Claude-Haiku-4.5, DeepSeek-V4-Flash, GPT-4.1), two audiences (expert and general), and 600 entities (200 chemicals, 200 genes, 200 diseases). Claude, DeepSeek, and GPT achieved CS ≥0.92 and QS≥ 0.94. The feedback loop improved CS and QS as the summaries were updated at each stage. Ablation experiment results show that pipeline components incrementally improve CS and QS. GPT achieved the highest CS and QS at 0.99 and 0.96, respectively.

**Conclusion:** Roots provides biomedical researchers and practitioners with more reliable and verifiable summaries by iteratively resolving inconsistencies through neurosymbolic reasoning, supporting a more reliable interpretation of biological relationships.

## 1. Introduction

Biomedical data is increasingly represented in structured, multitable databases that link entities such as chemicals, genes, phenotypes, and diseases. The Comparative Toxicogenomics Database (CTD; https://ctdbase.org/) [1] provides manually curated data describing how chemicals affect human health (via interactions with genes/proteins, phenotypes, and diseases) in tabular and graphical format. CTD uses controlled vocabularies and a structured notation paradigm (subject-verb-object) that is contextualized with additional data (e.g., anatomy, organism, and experimental conditions) to capture these interactions from scientific full-text articles. As of June 2026, CTD biocurators have curated over four million direct relationships. When these direct interactions are integrated (via shared controlled vocabulary terms), over 100 million toxicogenomic inference relationships can be computationally generated, providing users with a vast toxicology network of novel connections that can be leveraged to predict, develop, and test mechanistic hypotheses for chemical-induced disease pathways. However, the scale of these interaction networks makes it difficult for users to interpret entity-specific information.

Natural-language summarization offers a potential means of making such structured biomedical data more accessible and interpretable. Summarizing tabular data as text can potentially facilitate comprehension, but producing accurate and concise summaries of complex biomedical tables remains challenging since they are extensive and dense. Zaid et al. [2] note that summarization of clinical trial tables with comparable structured complexity to biomedical data often results in incomplete or incorrect output when Large Language Models (LLMs) are fed naive summary-generation methods.

Although LLMs provide a promising mechanism for transforming tabular data into readable summaries, they are prone to factual errors that may pose various threats in biomedical applications. LLM-generated output can have “hallucinations” (manufactured facts not derived from the source) or “omissions” (failure to include important facts) [3]. Asgari et al. [3] report that hallucinations and omissions in LLM-generated clinical notes lead to delayed diagnosis for patients. Similarly, recent applications of LLMs to biomedical text produce summaries that are easy to comprehend but often omit important content, making completeness a major limitation of LLM-based biomedical summarization [4, 5].

Traditional evaluation measures such as ROUGE [6] or BLEU [7] are inadequate because they measure n-gram overlap between generated and reference text and therefore may not capture semantic or factual consistency. Recent LLM inference and question-answering-based methods evaluate factuality by determining whether claims in a summary are supported by the source [8, 9, 10].

FLEEK [11], GraphEval [12], and FactAlign [13] construct KGs from both source and generated content and compare them to detect hallucinations and omissions. However, these tools operate on free-text sources, requiring triple extraction from both the source and the summary. Verification is therefore a comparison between two independently extracted triple sets rather than grounding against validated facts. Moreover, these tools detect inconsistencies without resolving them. Roots instead verifies claims against curated, manually validated CTD triples, yielding a reliable traceability guarantee, and uses that grounding to iteratively resolve unsupported claims rather than only flagging them.

**Table 1:** Statement of significance.

|  |  |
|---|---|
| **Problem** | Biomedical researchers and practitioners navigate large, interconnected datasets to understand entity-specific relationships for their use cases. Manual interpretation of such data is time-consuming and difficult to scale. |
| **What is Already Known** | LLMs are used for biomedical summarization. However, hallucinations and omissions remain important limitations. Most existing work focuses on summarizing free text rather than tabular data. Furthermore, summary evaluation methods rely primarily on text overlap, question-answering, or fact checks over free-text sources. |
| **What this Paper Adds** | Roots demonstrates a practical neurosymbolic pipeline for biomedical users by generating readable and verifiable summaries of CTD relationships. Roots combines LLM generation with symbolic KG verification using Scallop and a closed feedback loop that iteratively resolves summary inconsistencies rather than only detecting them. |
| **Who would benefit from the knowledge in this paper** | Developers and researchers designing LLM-based summarization systems of biological data, particularly those who need methods for factual verification, iterative refinement, and reliable summary evaluation in user-oriented applications. |

In this work, we present Roots. Roots is a neurosymbolic approach, combining the fluent language generation of LLMs with symbolic reasoning over a structured knowledge base so that each generated statement can be checked against validated facts. This pairing is well suited to CTD summarization: LLMs produce readable summaries but are prone to hallucinations and omissions, whereas CTD provides manually curated, validated relationships that can serve as ground truth. Roots exploits this by generating summaries from curated CTD triples and then using Scallop [14], a language for reasoning over structured facts, to verify that every claim in a summary is traceable to a curated triple. Unlike prior verification methods that only detect inconsistencies, Roots feeds unsupported claims back for iterative refinement, resolving them rather than merely flagging them. We contribute the following:

1. Roots *Pipeline*: A training-free pipeline that constructs a KG integrating CTD’s highly structured curation using controlled ontologies and vocabularies (e.g., MeSH [14], NCBI Gene [15]) and restricts LLM summarization in the KG at the input stage (CTD data and graph topology) and constrains it at the refinement stage (Scallop verification, readability, coherence, and structure). Summaries are generated for two audiences (general public and domain experts) and evaluated across three LLMs: GPT-4.1, Claude-Haiku-4.5, and DeepSeek-V4-Flash.
2. *Closed Feedback Loop*: KG triples are ordered by entity-specific attributes and injected into the LLM via chain-of-thought prompting. We use Scallop [16] to verify whether the generated claims are factual according to the KG. We resolve these inconsistencies, along with other structure-specific constraints, via iterative prompting.
3. *Correctness Score (CS) and Quality Score (QS)*: We propose CS to evaluate how a summary represents the input data for each biomedical entity, in terms of accuracy and constraints of the summary. The QS measures the readability, structure, and coherence of a summary. These scores are used to assess summary quality and guide refinement in the feedback loop.

To our knowledge, Roots is the first framework to combine CTD-curated KG evidence, Scallop-based verification, and audience-specific LLM summarization in a closed neurosymbolic pipeline.

## 2. Background and Significance

CTD [1] is an example of a large, complex biomedical tabular database. CTD is a manually curated and publicly available structured knowledge base that aggregates information about chemicals, genes, phenotypes, diseases, and their relationships. CTD biocurators use a variety of community-accepted controlled vocabularies and ontologies [17] (e.g., NCBI Gene for genes, MeSH for chemicals, GO for phenotypes) to capture their toxicogenomic information from the scientific literature.

As of June 2026, CTD contains over four million direct interactions for more than 19,000 chemicals; 58,000 genes; 7,000 phenotypes; and 4,000 diseases [18]. Because CTD manually curates using controlled vocabularies, independently derived direct interactions can be integrated (via their shared terms) to computationally generate more than 100 million additional toxicogenomic inferences relating chemicals, genes, phenotypes, and diseases. Surveying by hand or merging CTD reports for a particular data type (e.g., chemical or disease) involves manually extracting information from many tables.

A summarization tool would enable CTD users to more quickly surmise and understand how a particular entity interacts with others. Summaries might highlight emergent patterns that are not obvious from tables. To our knowledge, no tools exist to summarize CTD data.

### 2.1. Related Summarization Works

Traditionally, most biomedical summarization tasks have focused on semistructured text, such as clinical stories, literature abstracts, and electronic health records. Systematic reviews show that the majority of biomedical summarization tools target research papers or patient records [19, 20]. More recent approaches use LLMs to generate fluent summaries; however, these approaches suffer from problems such as omission of key information [3] and hallucinations [4, 8, 5].

Zhang et al. [21] and Wang et al. [22] introduce query-focused summaries of multitable inputs, including scientific and business data. Their approach serializes tables and uses LLMs to produce answer-focused summaries, showing promising results. However, their work has not been adapted to biomedical domains. We focus on generating summaries solely from tabular data without relying on specific queries.

Wang et al. [23] present a tool and dataset for generating tables from collections of scientific articles with LLMs. Although it is a text-to-table task, it describes challenges for table-to-text methods, such as content relevance. Fang et al. [24] demonstrate that

LLMs struggle with numeric reasoning, encoding relationships spanning multiple tables, and have low factual accuracy for tabular data.

GraphEval constructs a KG from LLM output and compares it with the input context [12]. GraphEval+ extends this approach with bidirectional triple extraction and semantic similarity matching before verification [25]. FLEEK extracts relational claims as triples and verifies them against a KG or web search [11]. HalluGraph applies triple extraction to RAG settings by decomposing errors into entity identification and relation preservation failures [26].

Graph topological structure has been explored in summary-related tasks. Zhang et al. [27] present GloSA-sum, an approach that works on free text, applying topological data analysis to sentence embedding graphs for structure-aware summaries. These studies demonstrate growing interest in structured-data summarization. However, they have not addressed summarization of extensive, multitable biomedical databases with entity-rich relations to varied audiences, as our work does. Additionally, prior KG summarization works have not combined curated biomedical KG inputs, symbolic claim verification, and resolving inconsistencies like Roots.

### 2.2. Existing Summary Evaluation Methods

Overlap-based metrics such as ROUGE [6], BLEU [7], and BERTScore [28] compute n-gram overlap—similarity of n characters or words between the generated summary and a reference. These are insensitive to factual consistency because a summary can achieve a high score even if it omits key facts or introduces invalid information.

Stelmakh et al. [29] present an exact string match evaluation metric that checks whether the exact string is present in the summary. However, their metric does not account for summary length, which is important because longer summaries have more opportunities to contain target terms and may receive higher scores without providing more concise or informative coverage. Wang et al. present QAGS [8], which generates questions from a summary and checks if answers agree with those from the source. QAGS is designed for unstructured textual summaries such as documents, and our method targets the summarization of structured biomedical KG data.

The CS measures the degree to which curated KG triples are in the summary using Scallop and penalizes omissions and hallucinations. The QS measures how readable, coherent, and structurally sound a summary is. CS and QS provide evaluation criteria that overlap-based metrics such as ROUGE and BERTScore cannot capture for structured biomedical summarization, where no gold-standard summaries are available.

Prior work has not combined curated biomedical KG inputs, symbolic claim verification using Scallop, and audience-specific generation within a single summarization pipeline.

## 3. Materials and Methods

This section describes the Roots pipeline, its key design choices, and the evaluation methods. We begin with an overview of the aggregate CTD dataset, followed by a description of each pipeline stage, the prompting strategy and model configurations used, and the CS metric.

### 3.1. Dataset

The data used for this work stem from CTD, which contains manually curated data linking chemicals, genes, phenotypes, and diseases to help explain how chemical exposures affect human health, sourced from the scientific literature. We used the following data to construct the KG.

1. *Chemical Data*: For chemical data, we generated summaries for chemical-gene interactions, chemical-disease relationships, and chemical-phenotype relationships.
2. *Gene Data*: For gene data, we generated summaries for gene-chemical interactions and gene-disease relationships.
3. *Disease Data*: For disease data, we generated summaries for disease-chemical and disease-gene relationships. For diseases, we focused only on “marker/mechanism” relationships, and not “therapeutic” associations to avoid conflating disease-associated factors with therapeutic interventions.
4. *NCBI (Gene) Data*: NCBI data contains standardized names and IDs for genes, which CTD uses. We supplemented gene summary information from NCBI, so the summary reader has more information about the gene.
5. *MeSH Data*: MeSH data contains standardized names and IDs for chemicals and diseases, which CTD uses. We supplemented chemical and disease definitions from MeSH if they were excluded from CTD data.
6. *Gene Ontology (GO) data*: GO data contains standardized names and IDs for molecular functions, cellular components, and biological processes, which CTD uniquely leverages as a controlled vocabulary source for phenotypes influenced by chemicals [30]. We use GO identifiers to supplement phenotype definitions where CTD definitions are not available.

### 3.2. Roots Pipeline

Roots is a neurosymbolic architecture in which a symbolic KG constrains and verifies neural LLM generation at every stage, without any model training or fine-tuning. It differs from retrieval-augmented generation (RAG) in a key respect: RAG conditions generation on retrieved text but provides no mechanism to check whether the generated output is actually supported by that evidence. ROOTS instead extracts the explicit factual claims a summary makes and verifies each one against curated KG facts using symbolic inference, so unsupported claims are detected and corrected rather than assumed correct. The source KG governs generation at three stages: input prioritization, chain-of-thought reasoning, and iterative output verification. As shown in Figure 1, the pipeline proceeds in five stages:

**Figure 1.**
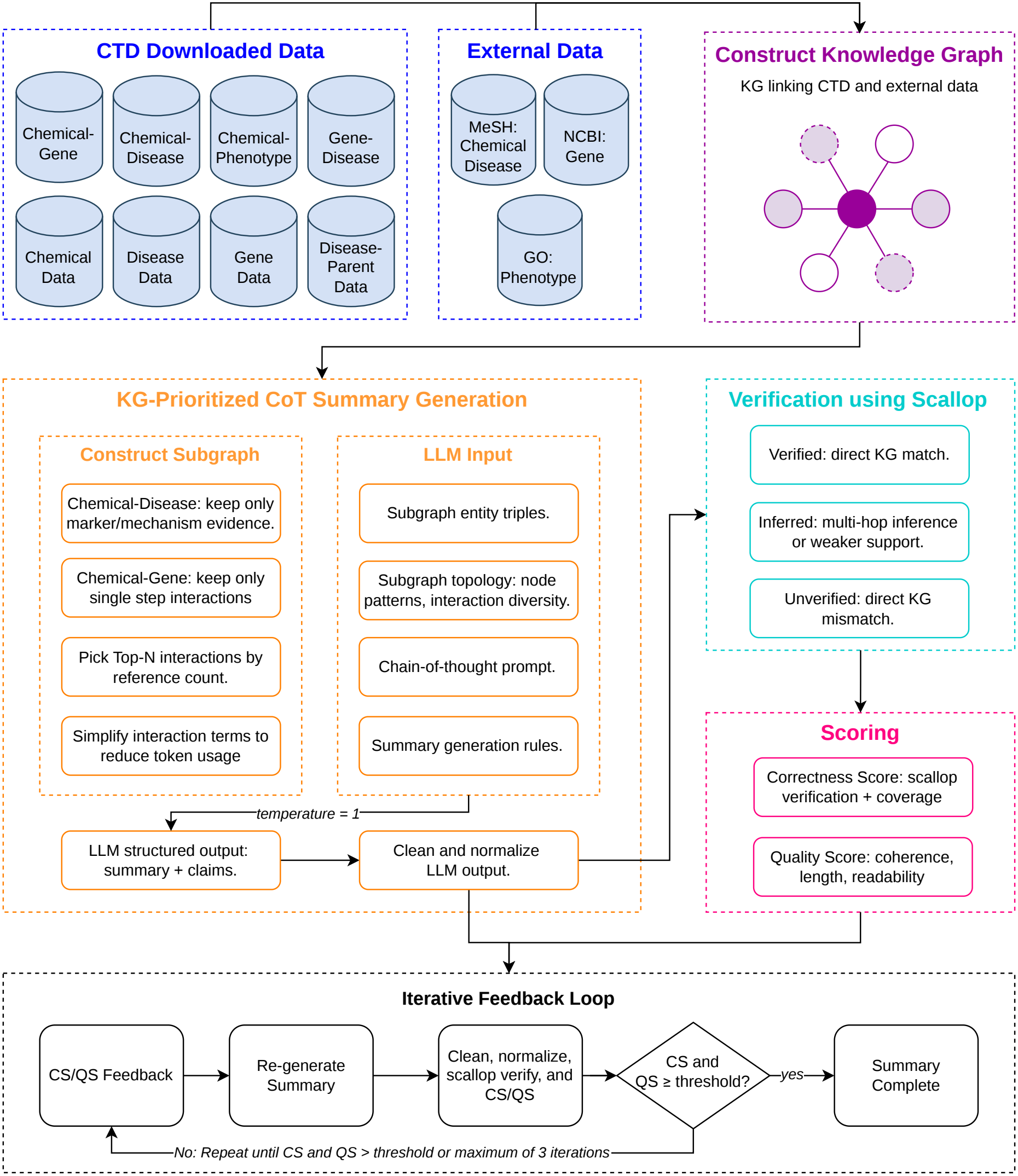
First, CTD, MeSH, NCBI, and GO data is converted into a KG (purple; top-right block). For each entity selected, we generate a subgraph of the top-*N* triples. Then, triples are ranked by entity-specific attributes and fed into the LLM alongside graph topology and a chain-of-thought prompt to generate structured, audience-specific summaries (orange; center-left block). Then (teal; center upper-right block) Scallop verifies each generated claim against the source KG. The summary is scored using the Correctness Score (CS) and Quality Score (QS) (magenta; center lower-right block). If both thresholds are met, we accept the summary; otherwise, we refine it and check whether the scores meet the threshold for up to three iterations (black; bottom block).

1. **Build Directed KG**. CTD data is enhanced with NCBI, MeSH, and GO data. Entities and their relationships are converted into triples, where the nodes represent biological entities (chemicals, genes, diseases, phenotypes) and edges represent curated relationships (e.g., chemical-gene interactions, gene-disease associations); CTD inference data is not included in the KG. Relationships are simplified to minimize token usage, where tokens are the units of text processed by an LLM. Fewer tokens shorten the prompt, allowing more relevant KG information within the model’s context limit and reducing computational cost.
2. **Graph Topology and KG-Prioritized Chain-of-Thought Summary Generation**. We select the top-*N* triples per entity (ranked by reference counts), where *N* is set to the minimum of 15 or actual connections to avoid empty data when constructing the subgraph. We derive the following graph topology features from the subgraph: interaction diversity (unique actions per entity pair with frequencies) and shared-neighbor patterns (pairs of nodes that share common connections across the subgraph). Then, the triples and graph topology are injected into the LLM via CoT prompting. CoT prompting enables the LLM to explicitly reason about relationships within the symbolic KG structure before summary generation. The LLM produces a structured summary (introduction, entity-specific association paragraphs, and conclusion sections) and extracts the claims expressed in that summary. Summaries are produced for two audiences: the general public and domain experts.
3. **Verification using Scallop**. Exact string matching between a claim and the KG is insufficient, because a summary may state a relationship that is not directly present but is logically entailed by curated facts, for example, a chemical-disease association implied by a curated chemical-gene and gene-disease pair. We therefore use Scallop [14], a declarative language that evaluates logical rules over structured facts, to classify each claim by reasoning over the KG rather than matching against it. Scallop combines the summary claims with KG facts to produce the final classification of each claim as Verified, Inferred, or Unverified. A claim is *Verified* when its subject, relationship, and object exactly match an injected CTD fact. A claim is *Inferred* when it is not directly supported but can be derived through allowed inference rules: directional weakening or multi-hop inference. Directional weakening generalizes a specific CTD fact (e.g., *increases expression* to *affects expression*), and multi-hop inference derives a new relationship by connecting two or more supported CTD facts. Claims that are neither directly supported nor derivable are labeled *Unverified*. Figure C.3 provides an illustrative example of Scallop classifications. We use Scallop to ensure that there is only CTD-curated data in the summary.
4. **Correctness and Quality Scoring (CS and QS)**. CS quantifies Scallop verification and missed triples. QS measures readability using the Flesch–Kincaid grade level [31] and Gunning Fog Index [32], length adherence, coherence using sentence-transformer embeddings [33] and cosine similarity between consecutive summary sections, and canonical entity name formatting compliance. A summary is acceptable when both CS and QS reach the threshold; otherwise, the summary is passed into the iterative feedback loop described in Step five.
5. **Iterative KG Comparison and Feedback Loop**. We compare generated claims against the source KG and provide the LLM with explicit feedback on inferred and unverified claims, direction errors, omitted source relationships, entity-formatting errors, and length violations. Missing KG relationships and unsupported or inferred claims are provided as revision constraints. Then, the LLM is prompted to revise the summary to follow the provided feedback. The loop repeats until the CS and QS thresholds are met or a maximum iteration count of three is reached.

### 3.3. Baselines

We evaluated Roots against three baselines by isolating the contribution of each pipeline component. For each of the baselines and Roots, we computed the same scoring metrics (CS/QS) to compare the summaries.

#### Naive Prompting (Naive)

The LLM received only the KG data with minimal prompting (to enforce output structure) to produce a structured summary for downstream comparison. No graph topology, Roots-specific reasoning and grounding instructions, canonical-entity constraints, or feedback loop were included. This baseline established a lower bound on how well the LLM summarizes CTD data when given raw KG triples and output structure with no additional context.

#### Roots without Graph Topology (NoGraph)

The LLM received the KG data along with the audience-specific system prompt and CoT instructions, but without the graph topology statistics. No feedback loop is applied. This baseline isolated the topology contribution.

#### Roots without Iterative Feedback Loop (NoFeedback)

The LLM received the full pipeline, but we stopped after the initial summary generation (*i*_0_). This isolated the contribution of the feedback loop.

### 3.4. Correctness Score and Quality Score

CS and QS are both in the range 0 to 1. The feedback loop continues if CS < 1 or QS < 1, or until the maximum of three iterations is reached, enabling us to measure how the iterations help to reach their maximum values of 1.

#### Correctness Score

CS (equations 1 and 2) measures summary correctness as a weighted sum of claim verification, source-data coverage, and unsupported inference. Precision (*P*) represents the proportion of LLM-generated claims that are verified by Scallop, where *N*_verified_ is the number of verified claims and *N*_generated_ is the total number of generated claims. Coverage (*C*) measures the proportion of verified data over the KG claims (*N*_injected_) represented in the generated summary. Inferred-claim rate (*I*) measures the proportion of generated claims classified as inferred using Scallop (*N*_inferred_). The weights prioritize verified claims (0.6) and coverage (0.4) and penalize inferred claims (0.5).

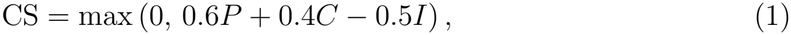

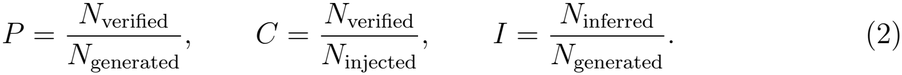

#### Quality Score

QS (equation 3) measures readability (*FK*_norm_ and *Fog*_norm_), length (*L*_norm_), coherence (*R*_norm_), and canonical entity naming (*C*_norm_) as a weighted sum. The Flesch-Kincaid grade level (*FK*) and Gunning Fog Index (*Fog*) are standard readability metrics. *FK* estimates the U.S. grade level required to understand text; *Fog* provides a similar assessment based on sentence length and word complexity. Both FK and Fog are from the textstat Python library.

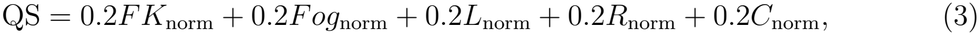

*FK*_norm_ (equation 4) normalizes the Flesch-Kincaid grade level to be between 14 (college senior) and 24 (graduate level) as the broad acceptable range reflecting the technical knowledge of biomedical summaries. A score lower or higher than this range is penalized for being overly simple or overly technical, respectively.

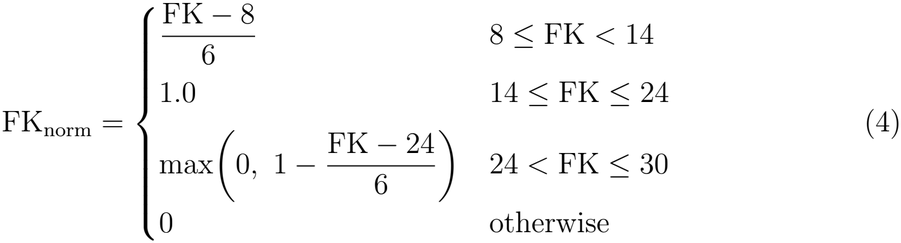

*Fog*_norm_ (equation 5) normalizes the Gunning Fog Index to be between 15 (college senior) and 29 (graduate level) as the broad acceptable range reflecting the technical knowledge of biomedical summaries. Similar to FK_norm_, a score lower or higher than this range is penalized. Since biomedical summaries contain unavoidable technical terminology, their raw readability scores are higher. Therefore, we use broad *FK* and *Fog* ranges as quality guardrails rather than target grade-levels to penalize excessively complex or simple terminology.

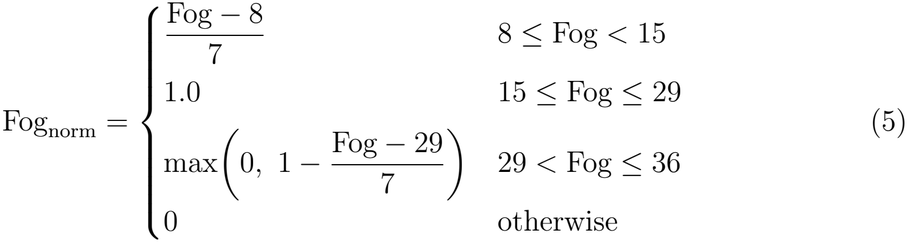

Length (*L*_norm_) penalizes summaries whose total word count (wc) is outside the range *W*∗, where *W* ^*\**^ = 350 for gene and disease summaries and *W* ^*\**^ = 525 for chemical summaries.

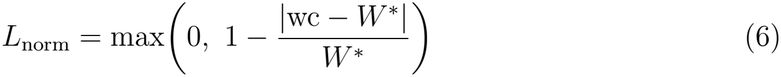

Coherence (*R*_norm_) measures the inter-paragraph similarity 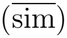 by computing the average cosine similarity between consecutive paragraphs using all-MiniLM-L6-v2 sentence embeddings with an optimal range of 0.4 to 0.7. A highly similar score means that the summaries are overly interconnected, reflecting highly repetitive content, and low values indicate abrupt topic shifts.

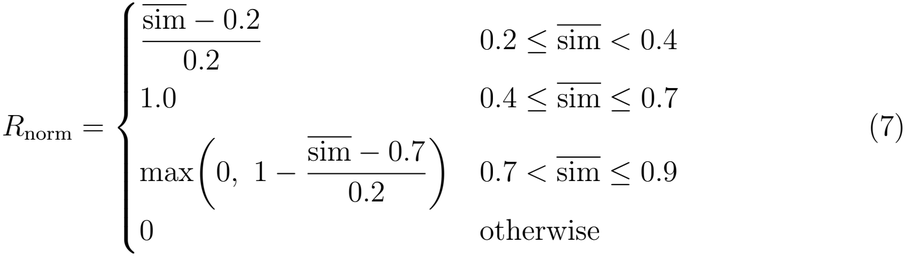

*C*_norm_ measures canonical-entity naming and bracketing quality described in Section 3.5. *C*_precision_ measures the proportion of bracketed entities that exactly match a canonical entity name, and *C*_recall_ measures the proportion of canonical entity mentions that are correctly bracketed. *C*_canonical_ measures whether bracketed entities preserve the exact canonical name rather than an altered form. *C*_compliance_ is a binary measure that equals 1 only when all canonical entity mentions are correctly bracketed.

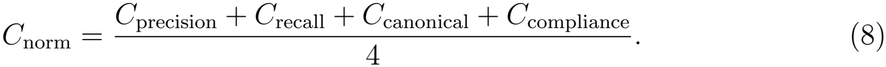

### 3.5. Key Design Choices

We designed our prompts and pipeline by balancing completeness and readability for CTD audiences. Further, we iteratively updated our prompts based on experimentation and CTD expert feedback. Remaining design choices are listed in Appendix A with prompt examples in Appendix B.

#### Audience-Specific Summaries

We generated two different summaries of the biomedical information for the needs of different audiences: biomedical experts and the general public. The researcher summary highlighted detail and technical precision for specialists in the toxicology field. In contrast, the public summary provided complex information in an easily understandable form to non-experts. The raw *FK* and *Fog* scores compared audience readability, and their normalized scores contributed to QS.

#### Canonical Entity Naming and Bracketing

Entity mentions in the summaries were required to use the canonical names defined in the KG and to appear in brackets. This standardization reduces ambiguity from aliases or altered entity names for reliable matching between summary mentions and KG entities during automated verification and downstream tasks such as entity linking when summaries are shown on the CTD webpage (not currently implemented in CTD).

#### Triple Ranking and Adaptive Top-N

All triples were ranked by reference count, defined as the number of papers that reported each relationship. The top *N* triples per entity were selected, where *N* = min(15, *c*) and *c* is the actual connection count for the entity. We set *N* = 15 to balance KG evidence with prompt size, retaining the most strongly supported relationships based on reference counts without overwhelming the LLM context.

## 4. Results

We evaluated Roots on three LLMs generating summaries targeted towards general and expert audiences to assess correctness (CS) and quality (QS). We selected entities using a stratified sampling strategy to cover both well-connected nodes (top 50) and moderately connected nodes (50 with ≥ 10 connections), and 100 entities sampled at random. Since no gold-standard summaries exist for CTD data, we evaluated computationally using CS and QS and manually by annotating 720 summaries (further described in Section 4.2). Appendix C, specifically Figure C.3 contains examples of model outputs and scallop verification examples from the dataset.

### 4.1. Ablation Study & Roots

Figure 2 presents the ablation ladder from *Naive, NoGraph, NoFeedback* (i.e., *i*_0_ before the feedback loop), and Roots. Across all models, *Naive* produces low CS values ranging from 0.32 to 0.42. The largest difference in CS occurs for GPT (0.38 to 0.99) for general audience summaries. QS improves consistently across conditions, increasing modestly from *NoGraph* (0.88) to Roots (0.96). From *NoGraph* to *NoFeedback*, QS shows little or no consistent improvement, and CS shows slight improvement, suggesting that graph topology contributes more to the overall quality of the summary than to coverage. These results demonstrate that the iterative feedback loop primarily improves factual correctness.

**Figure 2.**
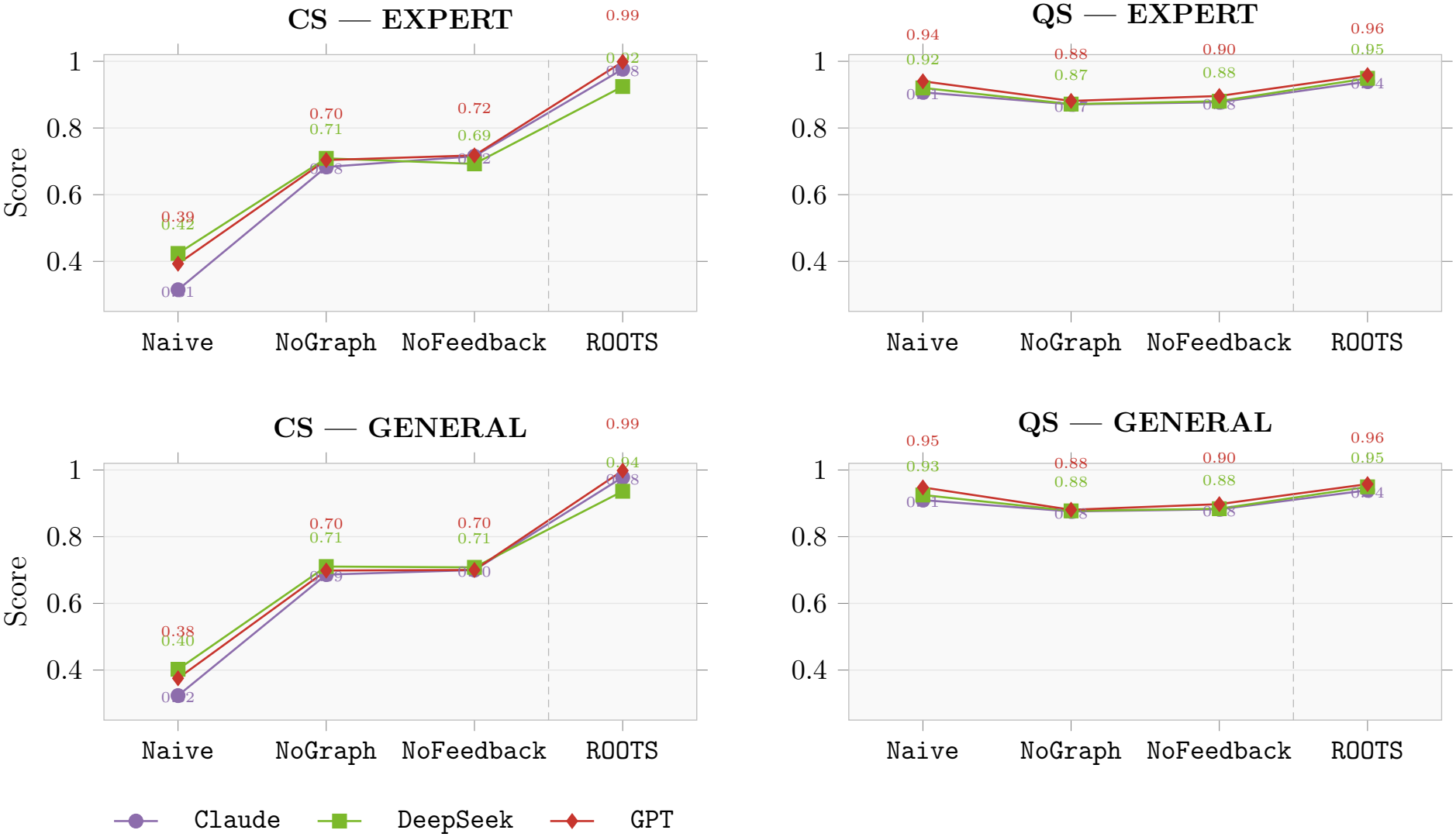
We evaluate `Roots` using three LLMs (Claude-Haiku-4.5, DeepSeek-V4-Flash, GPT-4.1), targeted towards two audiences (expert and general), and four conditions (*Naive, NoGraph, NoFeedback*, and `Roots`) on 200 chemicals, 200 genes, and 200 diseases (600 entities total). Ablation ladder results showing general and expert audiences for CS and QS from baselines to `Roots`. GPT shows the largest increase in CS (0.38 to 0.99). QS is more stable across all conditions compared to CS.

Expert audience summaries are consistently more complex, averaging 1.53 higher *FK* grade levels and 1.88 higher *Fog* points than general summaries. The change in grade levels is consistent with audience-specific prompting.

Figure 3 shows how CS and its individual components change across iterations with averaged metrics from general and expert audience summaries. The largest improvements for Claude and GPT occur after the first iteration from increases in precision (*P*) and coverage (*C*). Claude increases from *P* = 0.73 and *C* = 0.70 at *i*_0_ to *P* = *C* = 0.95 at *i*_1_ and GPT increases from *P* = 0.73 and *C* = 0.70 to *P* = *C* = 0.99. These improvements indicate that the first iteration removes unsupported claims and incorporates more KG data.

**Figure 3.**
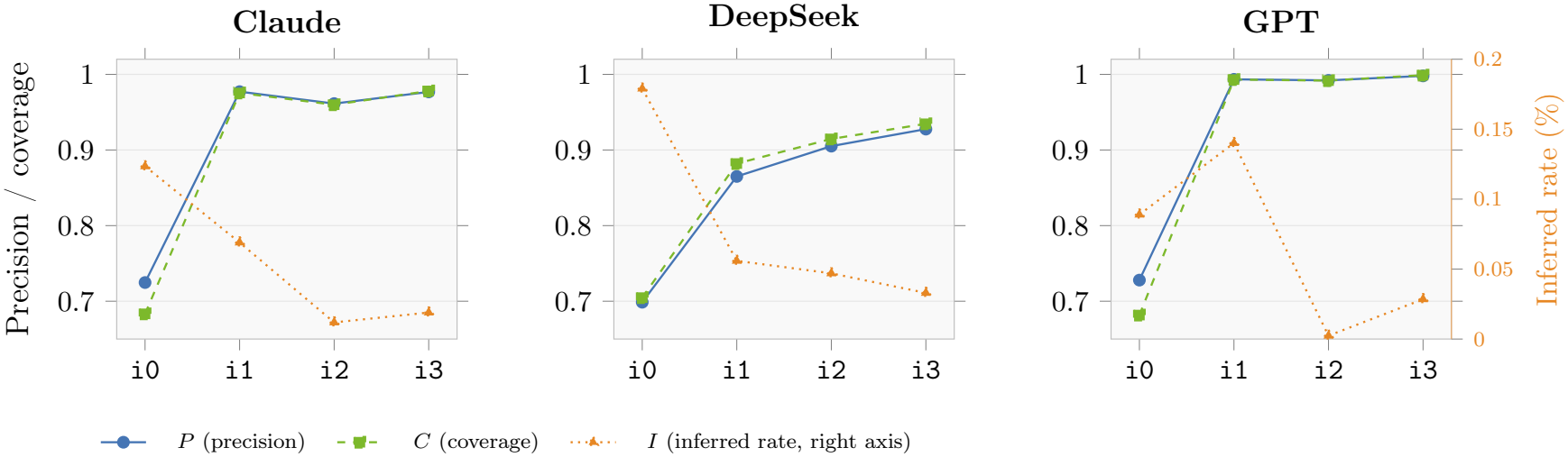
Correctness Score (CS) component progression across iterations; *i*_0_ (NoFeedback) to *i*_3_ (`Roots`) for Claude, DeepSeek, and GPT by averaging metrics for general and expert audience summaries. Claude and GPT show the largest initial gains from *i*_0_ to *i*_1_ in precision (*P*) and coverage (*C*). For Claude and GPT, inferred rate (*I*) is lowest at *i*_2_. DeepSeek improves more consistently across all iterations and components.

DeepSeek shows a more gradual increase in precision over iterations. *P* increases from 0.69 to 0.92 across *i*_0_–*i*_3_, and *C* increases from 0.70 to 0.93. For all three models, the inferred-claim rate (*I*) remains low (≤0.002), and often approaches zero in later iterations. DeepSeek incorporates the revision constraints more gradually across iterations. Claude and GPT achieved most of their revisions on the first iteration. GPT benefited at *i*_2_ with the lowest *I* and high *P* and *C*.

Figure 4 shows that improvements in QS are primarily driven by length adherence and, for GPT, canonical entity bracketing and naming. Claude’s length adherence score increases from 0.53 at *i*_0_ to 0.80 at *i*_3_; DeepSeek improves from 0.56 to 0.87, and GPT increases from 0.67 to 0.84. GPT also shows the largest improvement in canonical entity compliance (0.83 to 0.96). Readability remains consistently high for all models across all iterations (0.98 to 0.99), and coherence is also stable (0.54 to 0.57). The feedback improves length and canonical entity compliance rather than readability or coherence.

**Figure 4.**
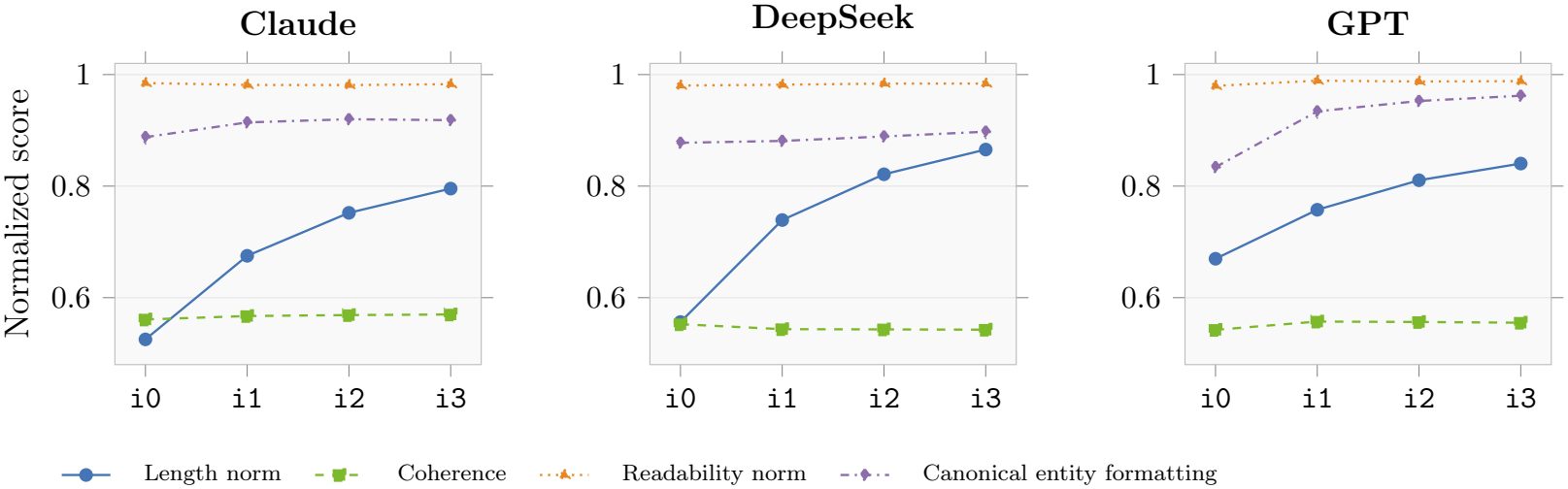
Quality Score (QS) components progress across iterations; *i*_0_ (NoFeedback) to *i*_3_ (`Roots`) for Claude, DeepSeek, and GPT by averaging metrics for general and expert audience summaries. Length adherence improves most consistently across iterations. Readability and coherence remain stable; canonical entity formatting also improves modestly.

Figure 5 displays changes across iterations for general and expert audience summaries, where S indicates summary-only changes, and C indicates claim-only changes. Summary changes occur when there is a new unclaimed entity in the summary with unchanged claims, and claim changes occur when there are new claims with no changes to the summary. Such cases were rare for all models. However, DeepSeek had the highest summary and claim changes.

**Figure 5.**
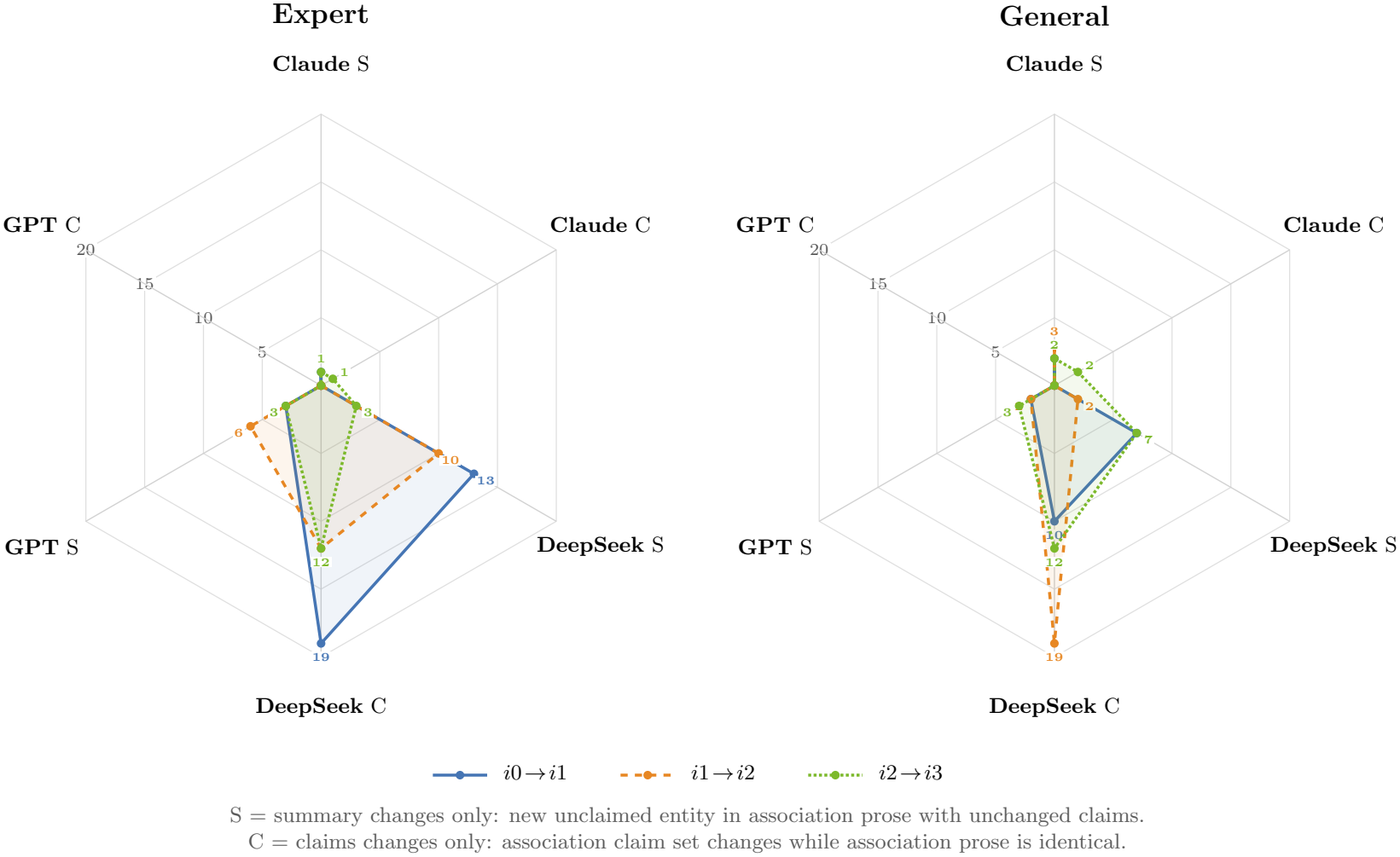
Changes across iterations in expert and general summaries. For each model, *S* indicates summary-only changes, where new entities are introduced with no changes to the extracted claim set, and *C* indicates claim-only changes, where the claim set is modified with no changes to the summary. Across models, there are more changes in early iterations than later iterations.

When we observed summary changes for both audiences and all iterations, 42 out of 70 occurred in DeepSeek, 19 in GPT, and nine in Claude (Figure D.1). Out of these 70 changes, 41 were chemical summaries, 22 were gene summaries, and seven were disease summaries. For summary changes, the models often added brackets for parent entities in disease sections of chemical and gene summaries and did not add a corresponding claim mention. This is expected behavior because parent entities provide context for describing disease relationships but do not represent separate direct relationships in the source KG that require an extracted claim.

Similarly, for claim changes, 84 out of 87 occurred in DeepSeek and three in Claude summaries (Figure D.2). Out of these 87 changes, 10 were chemical summaries, 48 were gene summaries, and 29 were disease summaries. The claim changes show that DeepSeek revises its extracted claim output even when the corresponding association prose remains identical. This is likely because claims are generated as a structured representation and are targeted by the feedback loop, allowing the model to correct or refine claims to better align with the KG without substantially rewriting the summary text.

### 4.2. Manual Summary Annotations

We manually evaluated 720 summaries generated for 60 entities: 20 chemicals, 20 genes, and 20 diseases. To capture variation, we sampled 20 entities from each entity type: five highly connected entities, ten with moderate connectivity, and five with low connectivity. For each entity, we evaluated summaries generated by Claude, DeepSeek, and GPT for both expert and general audiences at the initial iteration (*i*_0_) and final iteration (*i*_3_). The manual sample resulted in 12 summaries per entity and 60 summaries for each model-audience-iteration combination. The first author manually annotated all 720 summaries using a predefined rubric for completeness, fluency, audience fit, speculative content, and claims–summary agreement.

We manually evaluated each summary on five categories as reported in Figure 6. *Completeness, fluency*, and *audience fit* were scored on a 1–5 Likert scale: 1 = Poor, 2 = Weak, 3 = Acceptable, 4 = Good, and 5 = Excellent. Completeness measures whether the summary includes the provided information; fluency evaluates clarity, sentence structure, and readability; and audience fit evaluates whether the terminology and level of explanation are appropriate for the audience. *Speculative content* and *claims match* are scored on a binary scale. Speculative content is marked as 1 when an association paragraph makes an unsupported broad conclusion from the CTD evidence, and 0 otherwise. Claims match is marked as 1 when the generated structured claims are explicitly included in the summary text and 0 otherwise.

**Figure 6.**
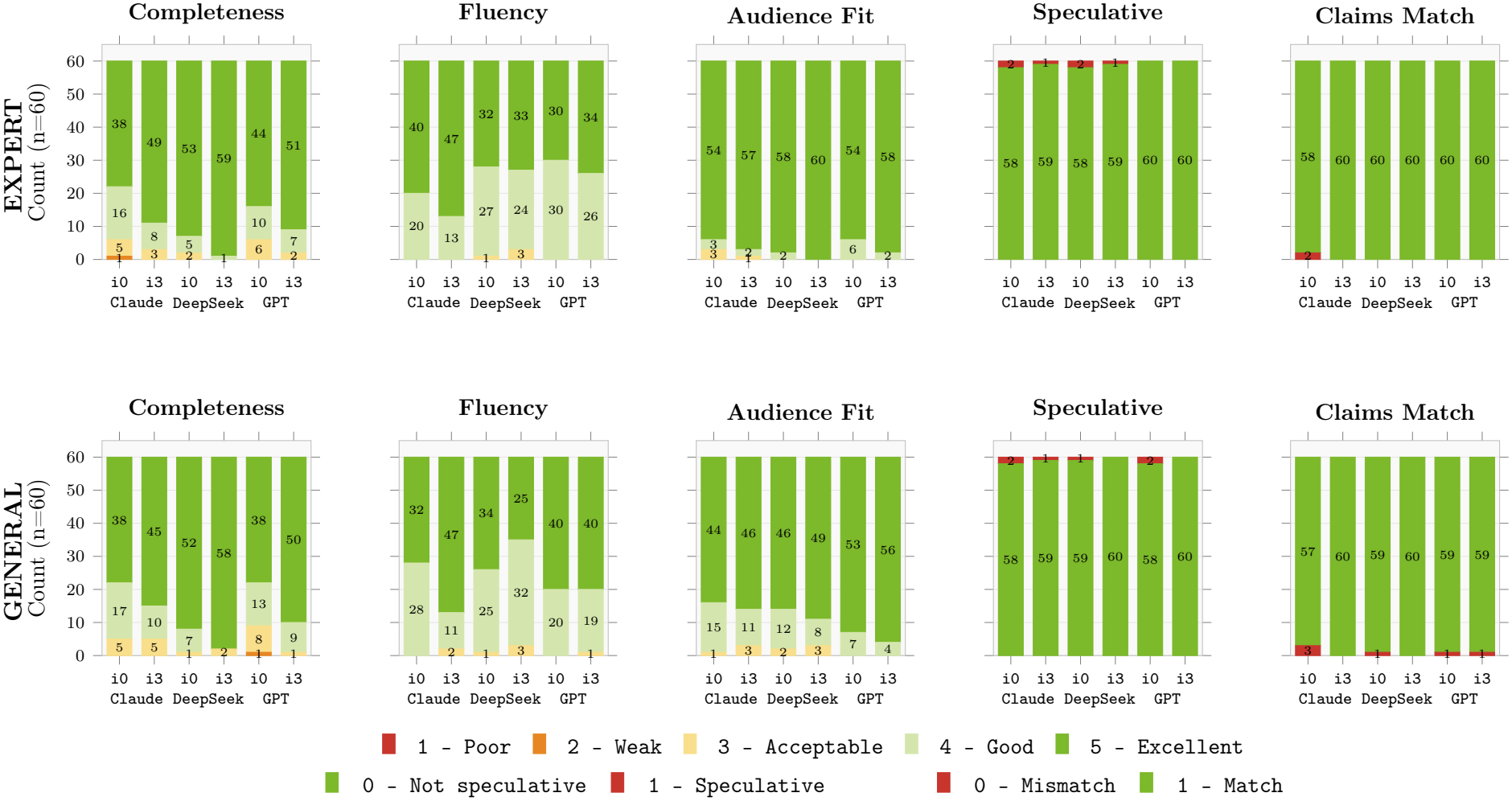
Manual annotations on a Likert scale of 1–5 for completeness, fluency, and audience fit. The speculative plot is scored on a binary scale (1 or 0)—the summaries either contain speculative content or do not contain speculative content. Iteration three produces summaries that are more complete, contain less speculative content, and have higher claims-summary agreement. Fluency is model-dependent: Claude improves, GPT remains stable, and DeepSeek decreases as summaries become denser.

Figure 6 shows the annotation distributions. Completeness improves, indicating that *i*_3_ recovers omitted KG information (Example 1). The average completeness of highly connected entities improves from 4.33 to 4.62 and 4.86 to 4.94 for low-connectivity entities.

Fluency is model-dependent. Claude improves slightly, and GPT remains stable. DeepSeek’s fluency reflects a coverage-readability trade-off in which DeepSeek preserves more KG relationships at *i*_3_, but often verbalizes them as repeated relation statements. As a result, its summaries become more complete but also more list-like and dense (Example 2).

Audience fit remains high across iterations. Most general audience summaries receive audience fit scores of four or five. The few lower-scoring cases generally contain long gene or chemical names without sufficient explanation. For Claude’s expert summaries, we observed that expert summaries often suited the audience, but they use jargon.

The models also display distinct writing styles. Claude often synthesizes associations into cohesive narrative explanations, improving readability but sometimes introducing speculative content. DeepSeek is more literal, preserving knowledge graph structure and individual interactions, which negatively affects fluency from *i*_0_ to *i*_3_. GPT generally falls between the two (Example 4). All models retain the canonical entity name in brackets for downstream purposes.

Speculative content is rare. Seven of the nine speculative *i*_0_ cases are corrected after refinement. Most speculative cases occur in disease entities and follow a common pattern where the model turns a valid association into a stronger causal conclusion. Example 3 illustrates this behavior, where a valid association with alfuzosin is incorrectly interpreted as evidence that it is an antiviral therapy for chronic hepatitis B. Finally, claims–summary mismatches are rare and decrease further at *i*_3_.

#### Roots Example Output 1: Claude — Completeness Improvement

**Entity:** Ethanol (Chemical)

**Audience:** Expert

**Completeness at** *i*_0_: 3

**Completeness at** *i*_3_: 5

**Excerpt [Gene Interactions] at** *i*_0_: *“[MAPK1] exhibits altered expression, splicing, and phosphorylation with increased activity, and [PPARA] shows altered expression with decreased activity and increased responsiveness.”*

**Excerpt [Gene Interactions] at** *i*_3_: *“[MAPK1] exhibits altered expression, splicing, and phosphorylation with increased activity. [PPARA] shows altered expression with decreased activity and increased response to substance*. ***The hepatic enzyme [GPT] displays increased activity, expression, and secretion***.*”*

#### Roots Example Output 2: DeepSeek — Completeness–Fluency Trade-off

**Entity:** Diethylhexyl Phthalate (chemical)

**Iteration:** *i*_3_

**Audience:** Expert

**Fluency:** 3

**Excerpt [Gene Interactions]:** *“It increases the cleavage of [CASP3] and increases its activity while also affecting its expression. The chemical affects the expression of [BCL2], [BAX], [CAT], [STAR], [HMOX1], and [AKT1], and affects the phosphorylation of [AKT1]. It affects the expression and activity of [CAT], [CYP19A1], and [ESR1], and affects binding to [ESR1], [PPARA], and [PPARG]. For [PPARA], it affects expression, decreases methylation, increases activity, and affects response to substance.”*

#### Roots Example Output 3: Claude — Treatment Assumption

**Entity:** Hepatitis B, Chronic (Disease)

**Iteration:** *i*_3_

**Audience:** Expert

**Speculative** 1

**Excerpt [Chemical Associations]:** *“Several antiviral medications are linked to chronic hepatitis B management, including [Lamivudine], [entecavir], and [alfuzosin]*, ***which are employed in therapeutic approaches to suppress viral replication and disease progression***.*”*

#### Roots Example Output 4: GPT — Balanced Detail and Context

**Entity:** ATIC (Gene)

**Iteration:** *i*_3_

**Audience:** Expert

**Completeness:** 5

**Fluency:** 5

**Audience Fit:** 5

**Speculative:** 0

**Excerpt [Disease Associations]:**

*“ATIC is associated with [AICAR Transformylase Inosine Monophosphate Cyclohydrolase Deficiency] and [Arthritis, Rheumatoid]. Furthermore, ATIC is connected with [Blindness] and with [Drug-Related Side Effects and Adverse Reactions]. ATIC is also linked to [Osteoporosis], which falls under the metabolic bone disease domain.”*

## 5. Discussion

Our results show that Roots is effective for summarizing structured biomedical data by combining LLM generation with symbolic knowledge-graph verification and iterative refinement. The LLM converts CTD relationships into readable summaries. Then, Scallop checks generated claims against the source KG. The LLM and KG combination, with iterative improvements using Scallop, is important for biomedical summarization because it avoids misrepresentation of underlying evidence.

The evaluated LLMs achieved CS ≥0.92 and QS ≥0.94. The ablation results (Figure 2) show that symbolic verification provides useful correction signals during refinement. Claude and GPT obtained most of their gains after the first revision. DeepSeek improved more gradually across iterations, suggesting that models respond differently to the verification feedback. The inferred-claim rate is low and generally decreases from *i*_0_ to *i*_3_ (Figure 3). Early summaries mainly omitted source relationships and introduced unverified claims.

In our manual analysis, we observed that highly connected entities are the hardest to summarize since they have more relationship data. DeepSeek generated summaries that more closely resemble a verbalization of the graph structure. Claude and GPT maintained more natural prose. Furthermore, we noted that models rarely introduced unverified relationships.

During our early experiments, we observed that when the LLM was not provided with canonical bracketing instructions, the models often introduced external knowledge, used non-CTD standard naming conventions, and excluded the majority of the data.

Requiring brackets and canonical entity names during generation may have constrained the LLM to only use provided data.

Ideally, CTD potentially plans to summarize curation activity for all curated chemicals, genes, phenotypes, and diseases. With almost 58K unique genes and 19K chemicals associated with 3.4M curated chemical-gene interactions alone, both performance and processing costs are key factors from a logistical perspective. On average, DeepSeek’s generation time is around 6.25s, which is substantially lower than GPT’s and Claude’s (12s and 14s, respectively) per summary. However, all three models achieved similar CS and QS scores. GPT and Claude have higher API costs per token than DeepSeek. GPT’s combination of high QS and CS makes it perhaps the most suitable model for large-scale summarization under the Roots pipeline. Alternatively, because CTD is a large database, DeepSeek is also attractive since it produced high CS and QS summaries at a fraction of the cost and time. Furthermore, since CTD is updated every month with new curated content, keeping AI-generated summaries up-to-date will require ongoing costs and strategic planning.

Currently, there are no summaries on CTD’s webpage. Instead, where official definitions are available, CTD imports the definitions to provide basic descriptive information on the entity. Roots extends this content by integrating curated chemical, gene, disease, and phenotype relationships into a broader summary. For example, a MeSH definition of acetaminophen describes the chemical itself (Figure C.1), whereas Roots also summarizes acetaminophen’s associated genes, phenotypes, and diseases (Figure C.2).

We also tested Roots on Gemini-3.0-Flash. Due to repetitive Gemini API failures, Gemini’s results are inconclusive because the model stopped generating summaries midway. When Gemini generated full summaries, it missed multiple annotations, made simple generalizations across the summary, and was list-like.

The primary value of the pipeline is verifiable facts. In a biomedical context, unsupported or misrepresented claims can mislead readers and misrepresent CTD-curated data. These claims were rare after refinement in the evaluated outputs. Furthermore, Roots is helpful for summaries that lack gold-standard examples, showing that Roots provides reliable summaries that can be verified.

*Limitations & Future Work*. There are several limitations that must be considered. First, the lack of a gold-standard evaluation. There are no human-annotated summaries for CTD entities. Therefore, it is not possible to measure precision and recall against ground-truth summaries. The CS and QS metrics are proxies for summary quality in the absence of gold-standard data, but they cannot capture all aspects of summary quality as a domain expert would, such as whether the summary is actionable for a researcher or whether the summaries introduce subtle misinterpretations of CTD data. Future work could investigate automated prompt optimization that searches over prompt structure and instructions, with CS, QS, and expert-derived criteria as fitness functions. Second, the feedback loop is capped at three iterations. The feedback loop terminates at three iterations, even if CS and QS thresholds are not met. For models such as DeepSeek, where CS is lower, additional iterations may push summaries to full CS and QS verification. Future work can explore the complexity of termination criteria and investigate whether additional iterations are beneficial for model or entity types. Third, the manual evaluation was performed by a single annotator involved in developing Roots, introducing potential annotator bias. Future work should include independent domain-expert annotation and inter-annotator agreement analysis. Fourth, Roots is evaluated only on CTD data, even though the pipeline is designed to be database-agnostic. The pipeline’s generalizability to other structured knowledge bases (e.g., DrugBank, DisGeNET) has not been validated. Applying Roots to additional sources would confirm whether the pipeline components transfer appropriately.

## 6. Conclusion

In this work, we present Roots, a training-free neurosymbolic pipeline for audience-specific summarization of CTD data. Roots constructs a KG from CTD data and generates structured summaries using KG data, graph topology, CoT prompting, and verifiable claims. We use Scallop to verify and refine the summaries via a closed feedback loop. We evaluated Roots using three ablation baselines on three LLMs, two audiences, and 600 entities (200 chemicals, 200 genes, and 200 diseases).

DeepSeek, Claude, and GPT achieved CS ≥0.92 and QS ≥0.94 with the Roots pipeline. CS improved across refinement iterations. Recovering omitted relationships and correcting unsupported or misaligned claims improved CS. Hallucinations were rare because the models were given substantial supporting data and operated under structured-generation constraints that limited summary generation to the provided content. Overall, Roots demonstrates how neurosymbolic reasoning can combine the flexibility of LLM generation with the traceability of structured biomedical knowledge, enabling summaries that are both readable and verifiable.

## Funding

This work was supported by the National Institute of Environmental Health Sciences (NIEHS) of the National Institutes of Health [grant number U24ES033155]. The funder had no role in study design, data collection and analysis, decision to publish, or preparation of the manuscript.

## CRediT Authorship Contribution Statement

- **Sanjana Cheerla:** Investigation, Software, Data curation, Formal analysis, Validation, Visualization, Methodology, Writing – original draft, Writing – review & editing
- **Allan Peter Davis:** Conceptualization, Supervision, Project administration, Writing – review & editing
- **Thomas C. Wiegers:** Conceptualization, Supervision, Project administration, Writing – review & editing
- **Steffen Heber:** Methodology, Supervision, Writing – review & editing
- **Carolyn J. Mattingly:** Conceptualization, Supervision, Project administration, Resources, Writing – review & editing
- **Kemafor Anyanwu:** Methodology, Supervision, Writing – review & editing
- **Munindar P. Singh:** Methodology, Supervision, Writing – review & editing

## Declaration of Competing Interest

The authors declare that they have no known competing financial interests or personal relationships that could have appeared to influence the work reported in this paper.

## Data Availability

The code and data are available at https://github.com/sanjucheerla/ROOTS

## Declaration of generative AI and AI-assisted technologies in the manuscript preparation process

During the preparation of this work, the authors used generative AI tools (Claude and ChatGPT) to assist with code development and debugging, update existing LaTeX figure templates using author-generated data, and improve manuscript clarity, with the AI acting as a reviewer and not for writing assistance. After using these tools, the authors reviewed, verified, and edited the content as needed and take full responsibility for the content of the published article.

## Appendix A. Design Choices

These are the remaining design choices made when designing the prompts and pipeline.

### Prompt Structure

All prompts for the summarization task have three distinct components: context, task, and constraints. Context is the tabular data along with a description of the data. Task instructs the LLM to summarize the tabular data with emphasis on human readability. Constraints attempt to force the LLM to restrict the generated summary based on criteria developed by CTD domain experts and the target audience.

### Direct Curated Evidence Only

CTD-curated relationships are the sole KG evidence fed to the LLM. No CTD-calculated inference relationships are included in the source KG used to generate the summaries. This allows the generated summaries to be based on relationships directly supported by CTD-curated evidence.

### External Definition Enhancement

We supplement description data from external resources such as MeSH, NCBI Gene, and the Gene Ontology. These include entity definitions as well as entity metadata for chemicals, genes, phenotypes, and diseases. External enrichment is only used for descriptive purposes.

### Relationship Simplification

CTD relationships may also include more complex interaction labels that are less effective at reducing prompt length. We omit the interaction label and maintain the relationship direction and semantics when converting it into the prompt. For input efficiency, we represent the semantic meaning of the directions with short forms `inc`, `dec`, and `aff`.

### Graph Topology Context

Apart from the entity triples, Roots also appends the subgraph structure information from the selected entity subgraph. Topology context consists of relationship frequency, interaction diversity, and common-neighbor patterns. These features inform the LLM about the structure of the given relationships without expecting the model to recover the graph structure from a serialized list of triples alone.

### Explicit Claim Generation

The LLM should produce, in addition to each natural language summary, a set of structured claims. Each claim is a relation expressed in the summary using the structured subject-relationship-object representation for the corresponding summary section. Producing claims explicitly has the benefit of allowing a symbolic verifier to compare the directly expressed relation to the KG evidence. We verify that the claims are appropriately generated in our manual evaluation as described in the Results section of the manuscript.

### Scallop Inference rules

The reasoning via symbolic inference is restricted to a set of predetermined cases. The cases are: directional weakening, e.g., inferring the more general *affects* relationship from the more specific *increases* relationship; and path inference, e.g., inferring a chemical-gene-disease relationship. Limiting the inference cases can help isolate the supported derived relationships and unsupported LLM-generated assertions.

### Model Selection and Hyperparameters

We tested three LLMs: GPT-4.1, Claude-Haiku-4.5, and DeepSeek-V4-Flash. For LLM hyperparameters, we set the temperature to one to prefer varied, natural-sounding summaries, preventing them from being too repetitive or rigid.

### Output Structure

In our initial experiments, we observed that the LLM consistently generated a concluding statement that synthesized or inferred implications from the provided data, even when explicitly instructed not to do so. Because CTD summaries are intended to remain descriptive and avoid suggestive content, we introduced a separate “conclusion” field in the output structure (see Figure B.7 for output structure and Figure C.2 for a conclusion example). The model is allowed to place such synthesized content in this field, which is subsequently excluded from the final summary and metrics.

## Appendix B. Prompt Examples

This appendix presents the prompt components used for Naive, NoGraph, NoFeedback, and Roots. Figure B.1 shows the structured KG evidence supplied to the LLM, and Figure B.2 shows the graph-topology context. Figure B.3 presents the audience-specific role instructions. Figure B.4 shows the minimal Naive system instruction. Figures B.5–B.6 show the additional reasoning, style, and entity-formatting instructions used by the Roots conditions. Figure B.7 shows the entity-specific generation and claim-extraction prompt.

The conditions are assembled from these components as follows. Naive uses the audience role, minimal system instruction, entity-specific output structure, claim instructions, and KG evidence, but excludes the Roots reasoning rules, canonical-entity rules, and topology context. NoGraph adds the Roots reasoning and canonical-entity instructions but excludes the topology context. NoFeedback uses the complete initial Roots prompt, including topology, but stops after the initial generation (*i*_0_). Full Roots uses the complete initial prompt and, for subsequent iterations, the revision system prompt and evaluator feedback shown in Figures B.9 and B.10.

**Figure B.1.**
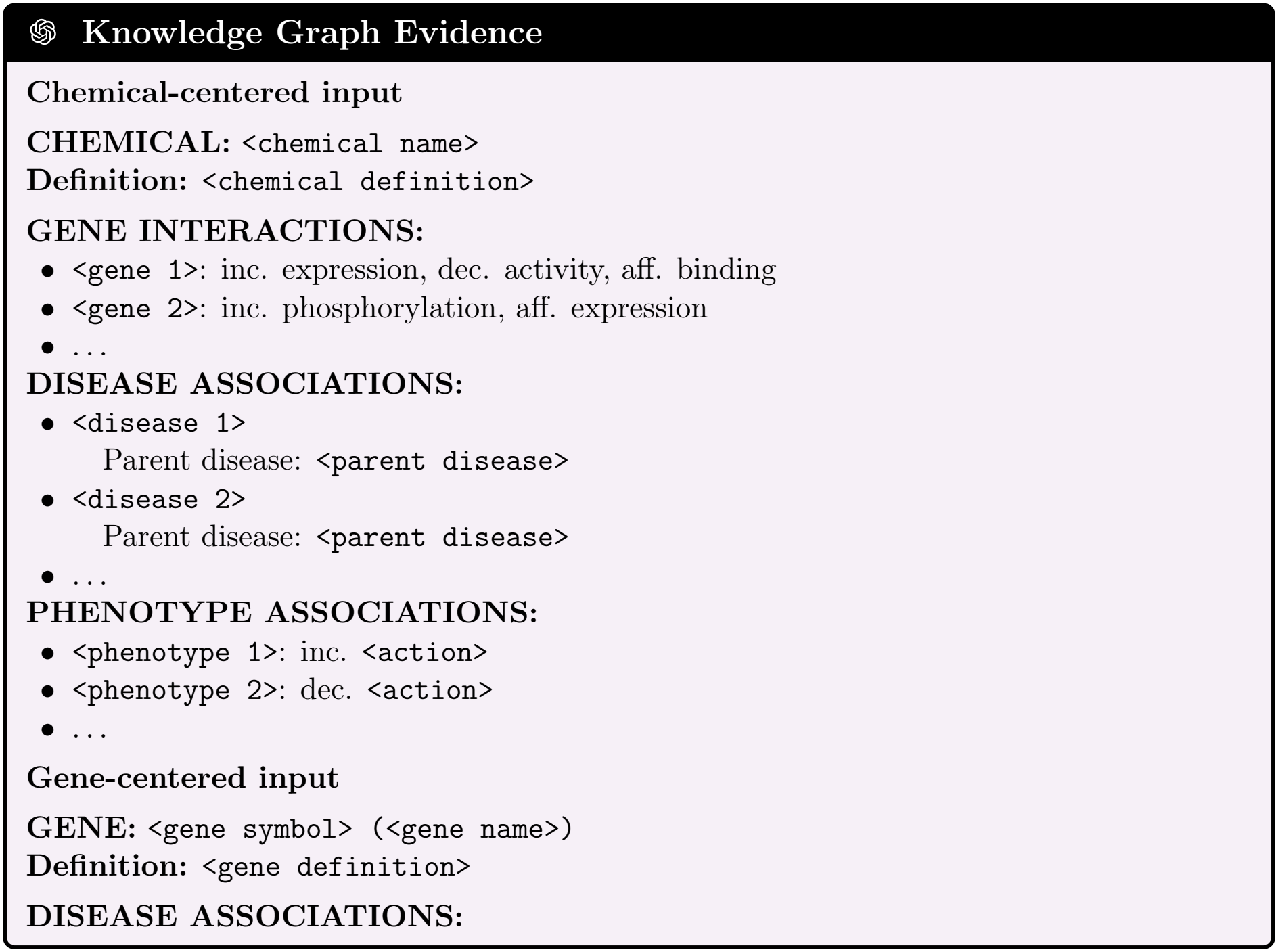
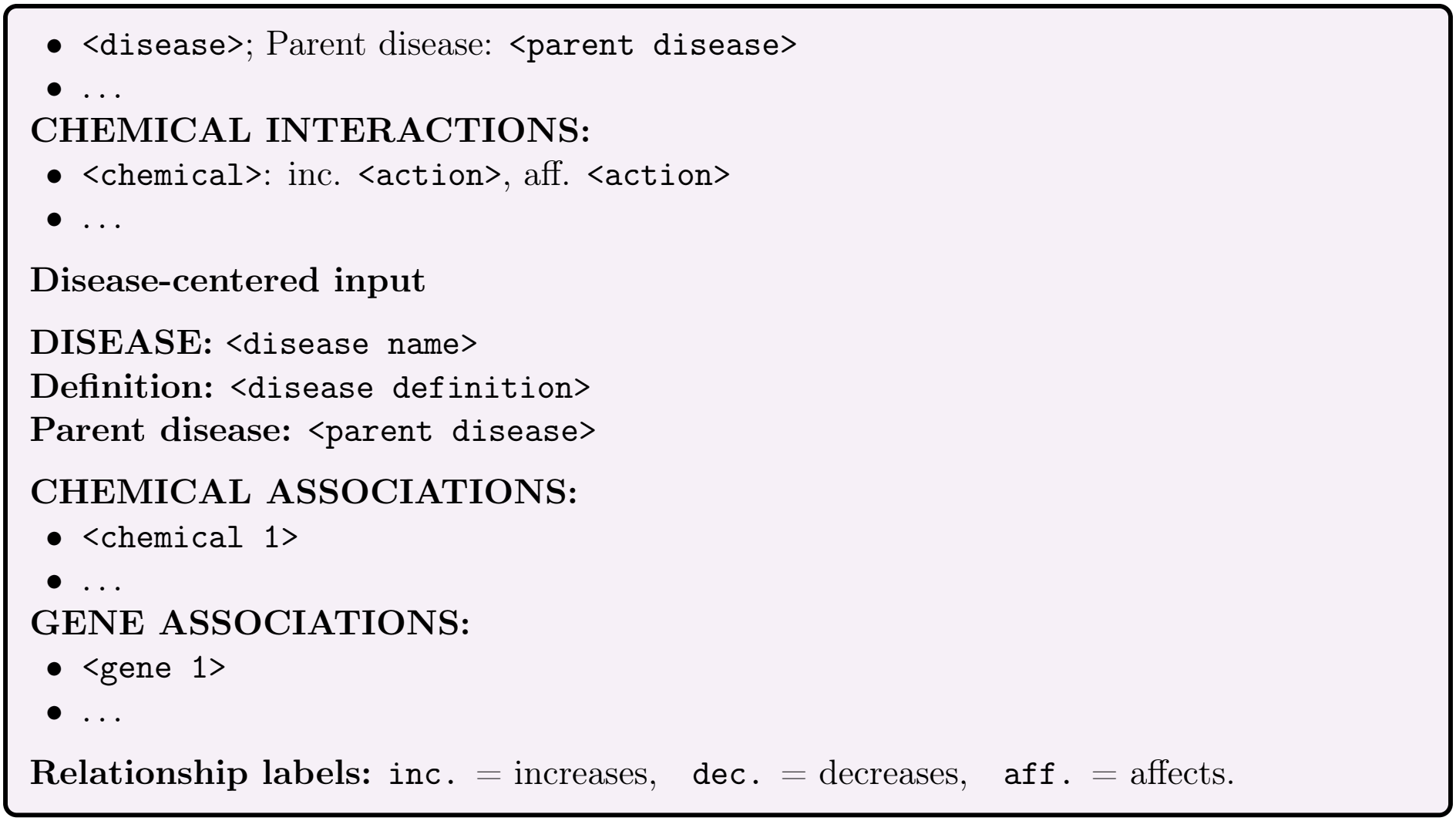
Generalized KG evidence supplied to the LLM for chemical-, gene-, and disease-centered summaries. Relationships are ranked before prompt construction, and interaction directions are compressed as `inc.`, `dec.`, and `aff.`.

**Figure B.2.**
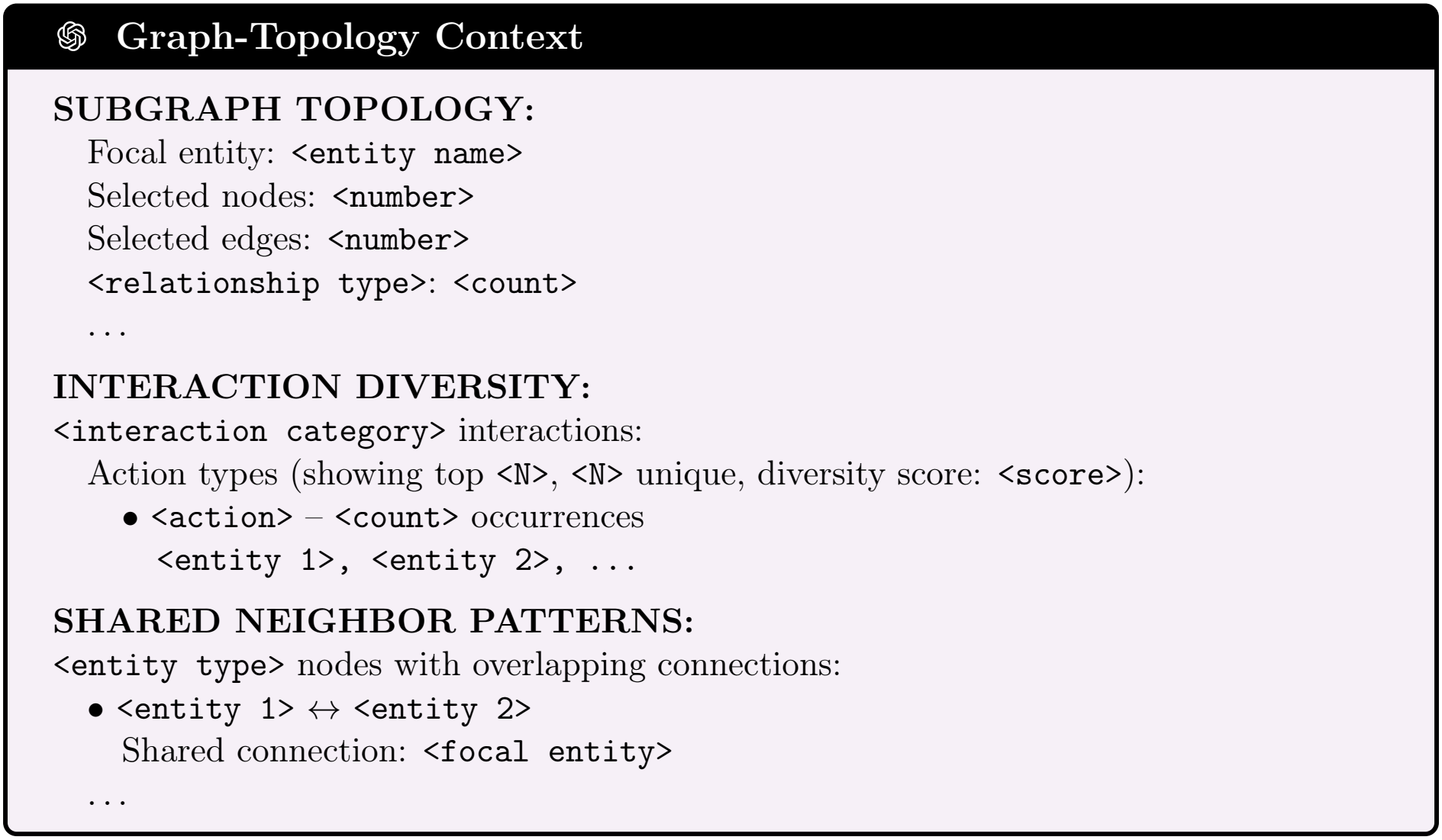
Generalized graph-topology context supplied for the full Roots and NoFeedback conditions. The prompt describes subgraph size, interaction diversity, and shared-neighbor patterns. NoGraph and Naive omit this block.

**Figure B.3.**
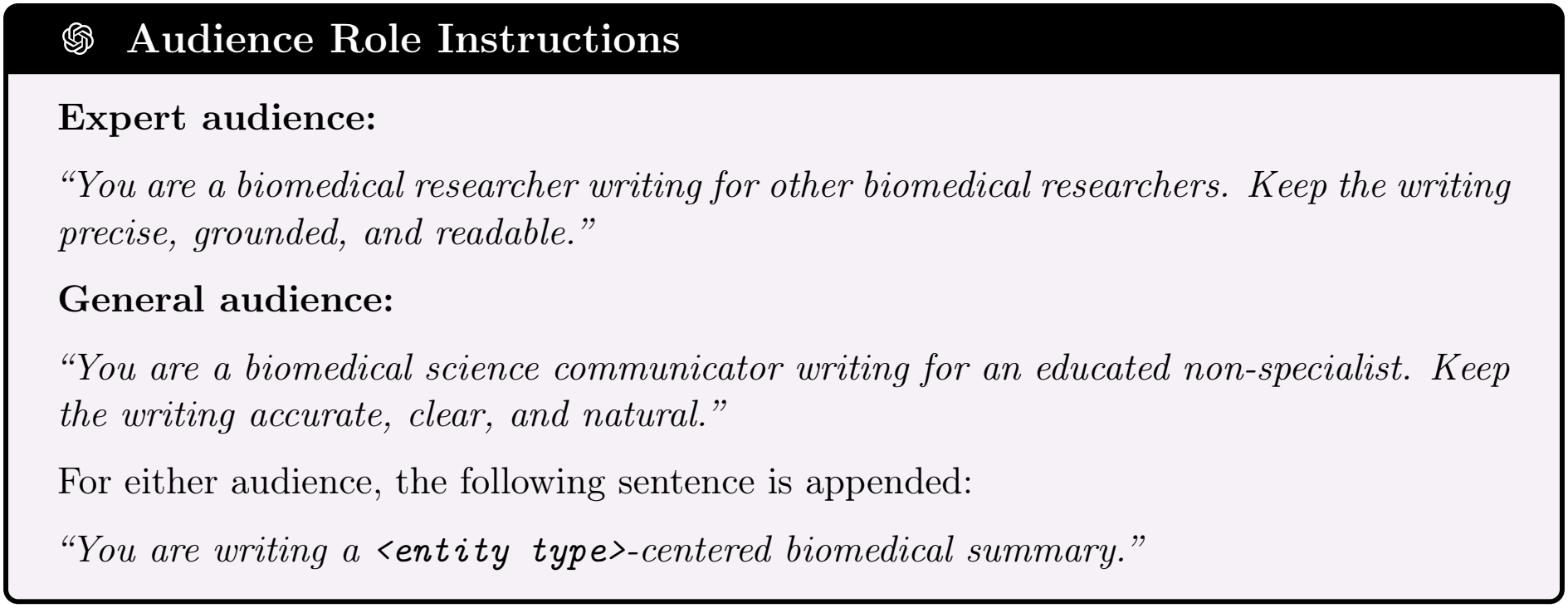
Audience-specific system instructions used by the prompt-generation code.

**Figure B.4.**
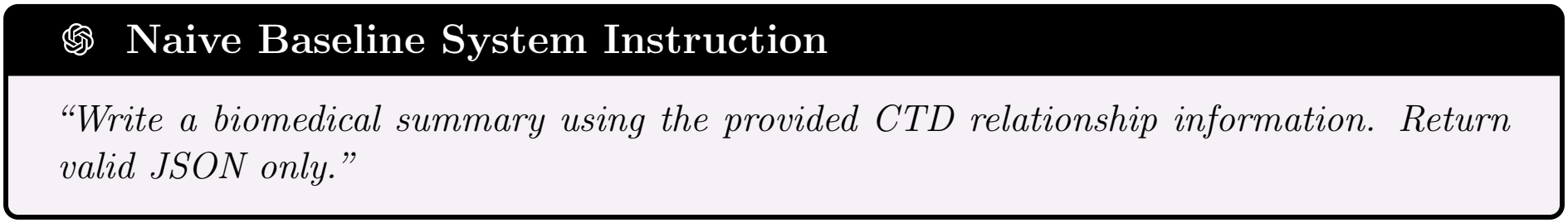
Minimal system instruction used for the Naive baseline. The implementation also prepends the corresponding audience-role instruction from Figure B.3 and uses the entity-specific user prompt in Figure B.7, but excludes Roots-specific reasoning, canonical-entity instructions, and topology.

**Figure B.5.**
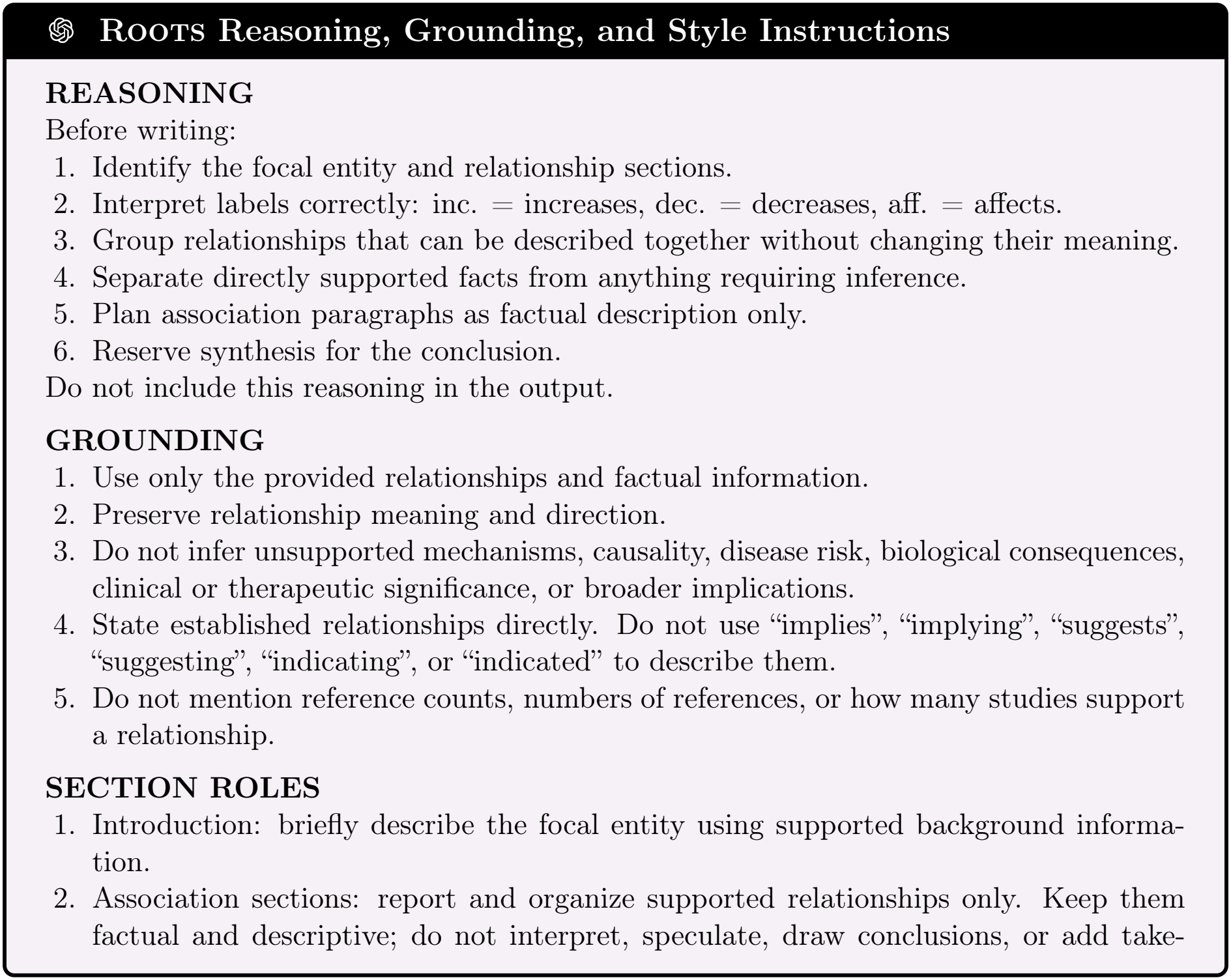
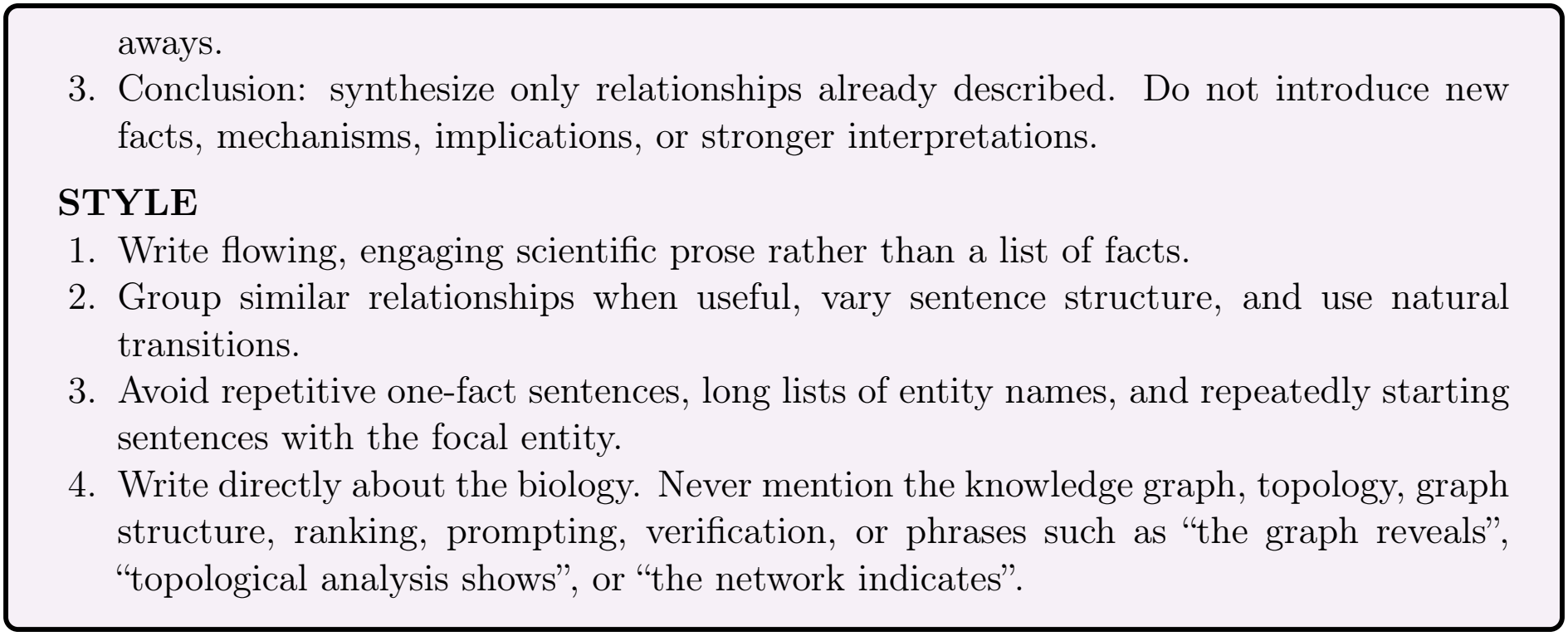
Reasoning, grounding, section-role, and style instructions used in NoGraph, NoFeedback, and full Roots. These instructions are excluded from the Naive baseline.

**Figure B.6.**
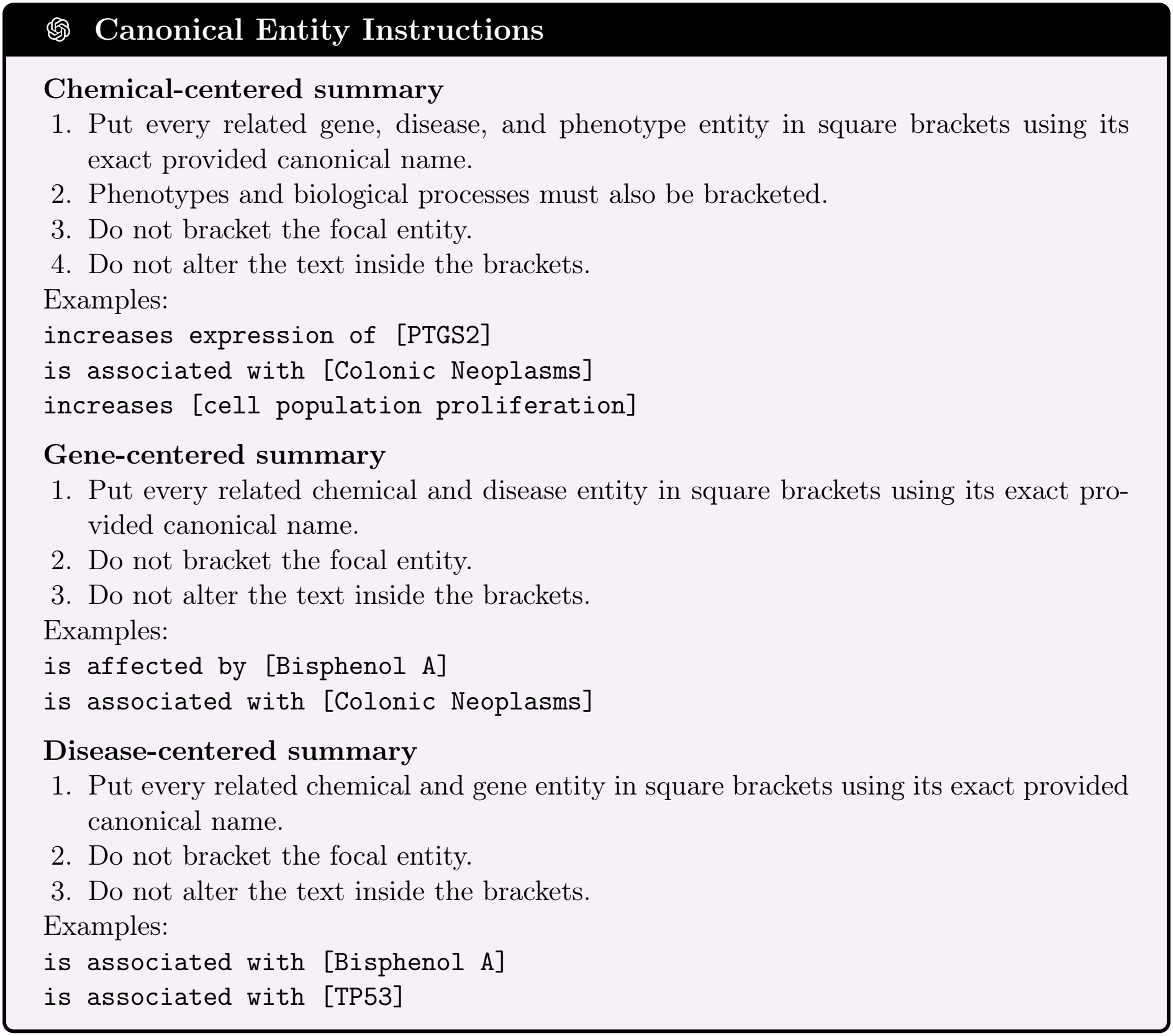
Canonical entity names and bracketing instructions used by NoGraph, NoFeedback, and full Roots.

**Figure B.7.**
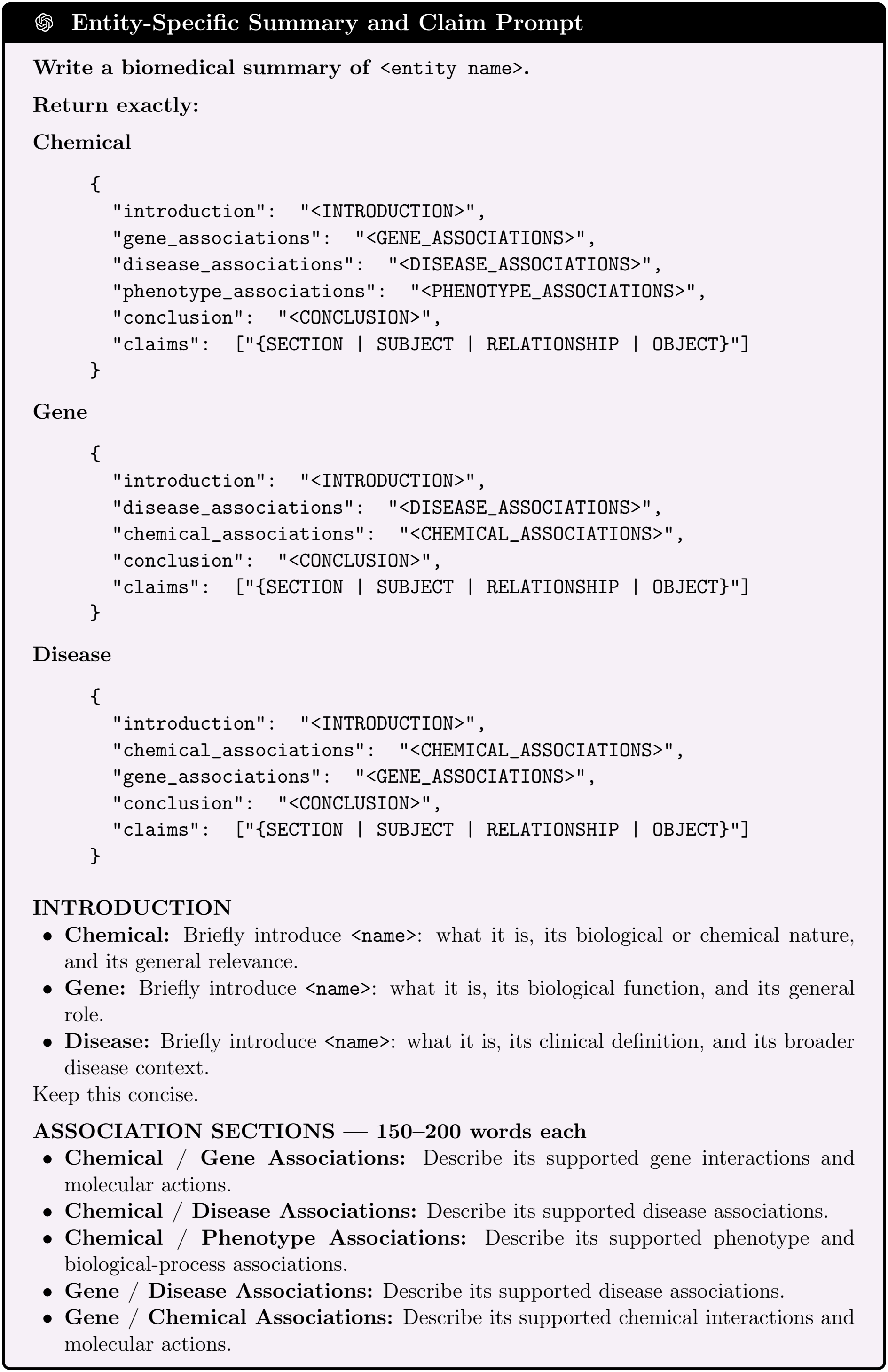
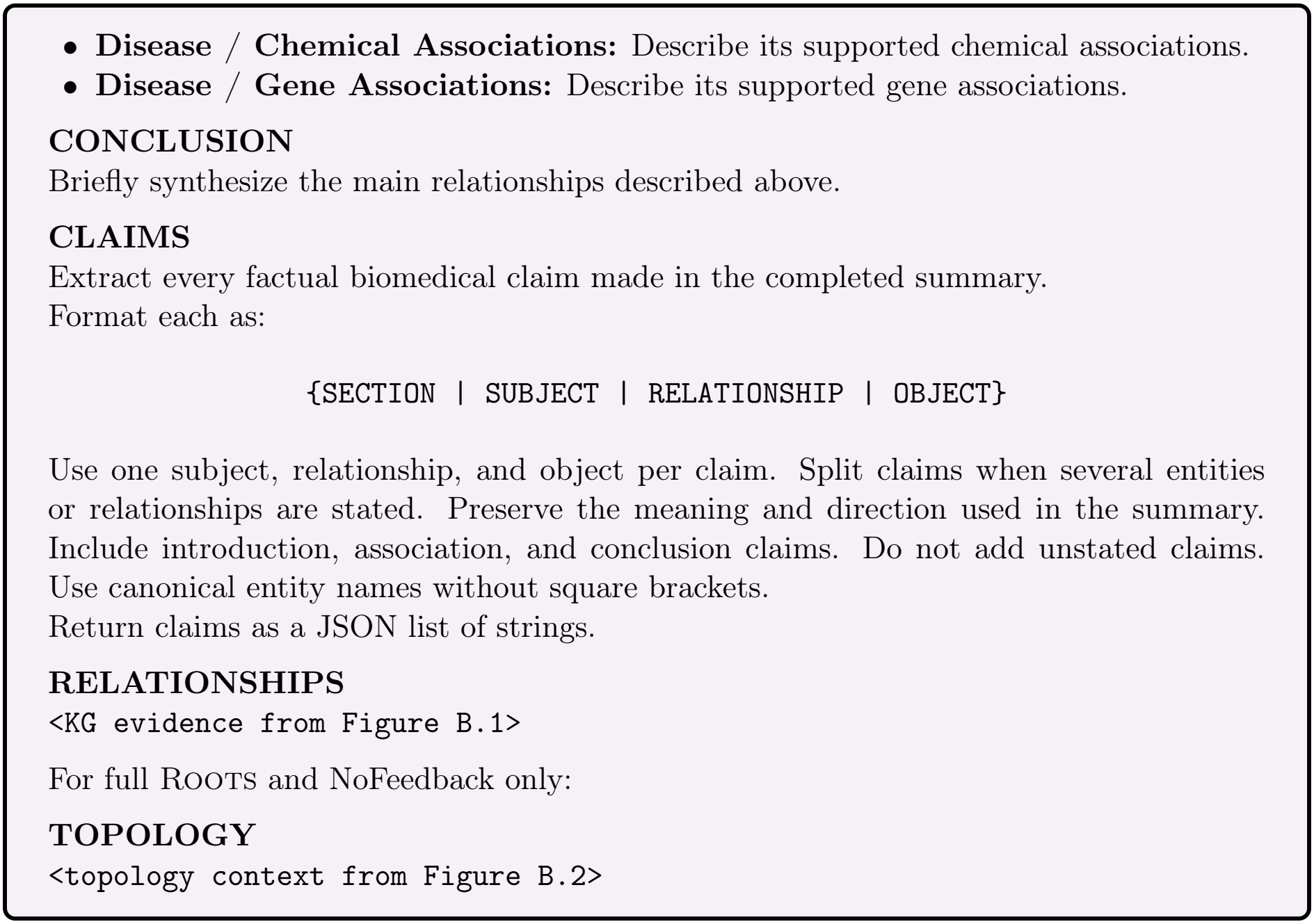
Entity-specific user prompt and required JSON structure. Association sections differ by focal entity type. The topology block is appended only when topology is enabled.

**Figure B.8.**
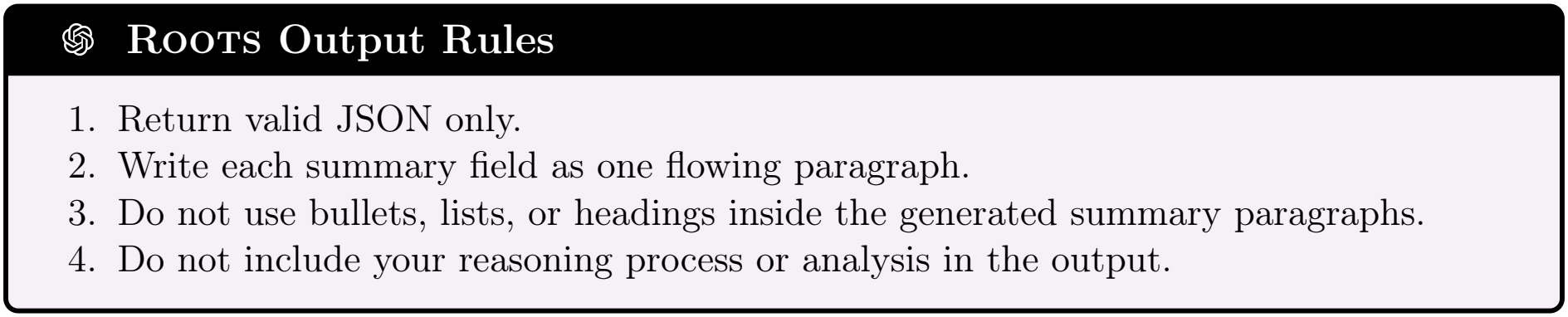
Additional output-format instructions used by NoGraph, NoFeedback, and full Roots.

**Figure B.9.**
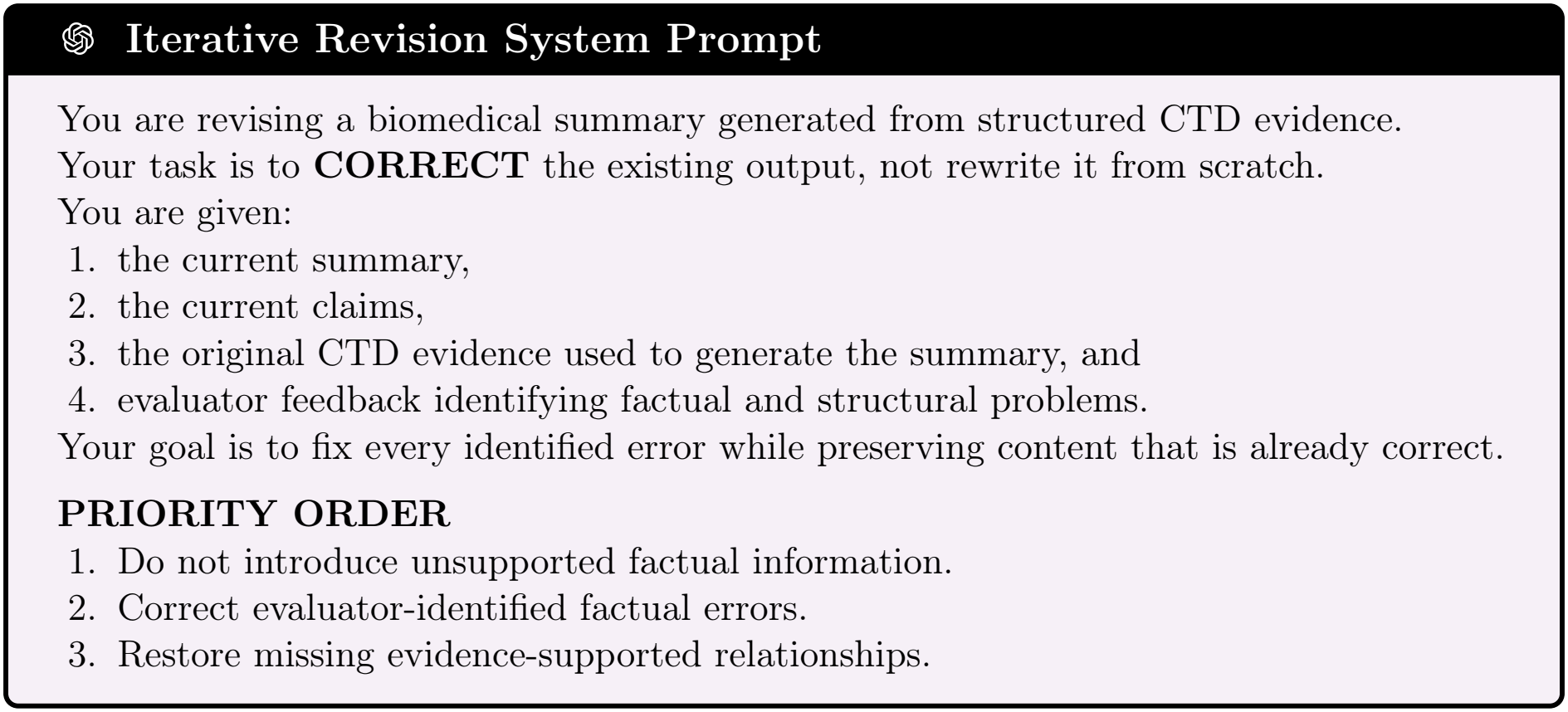
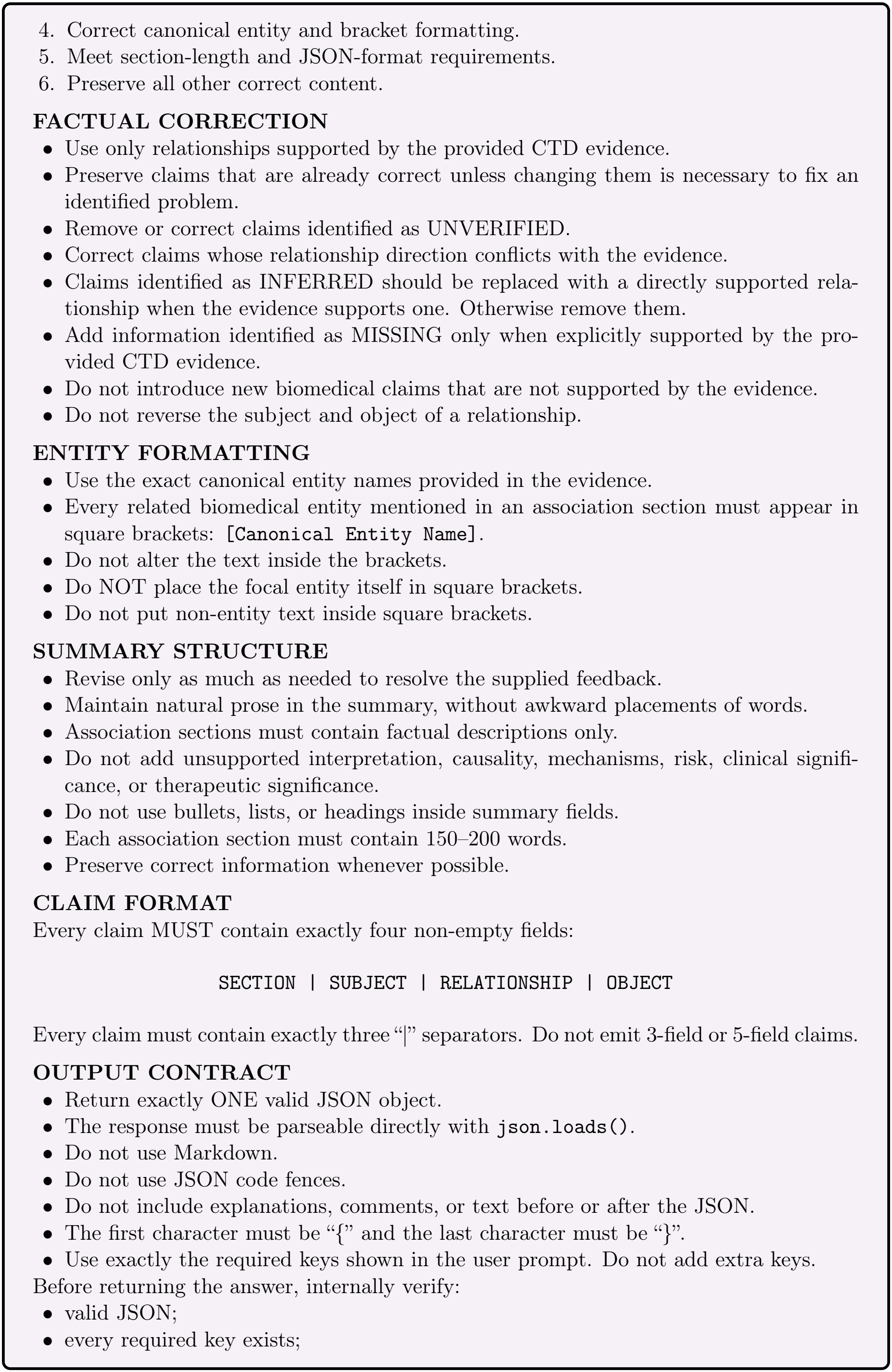
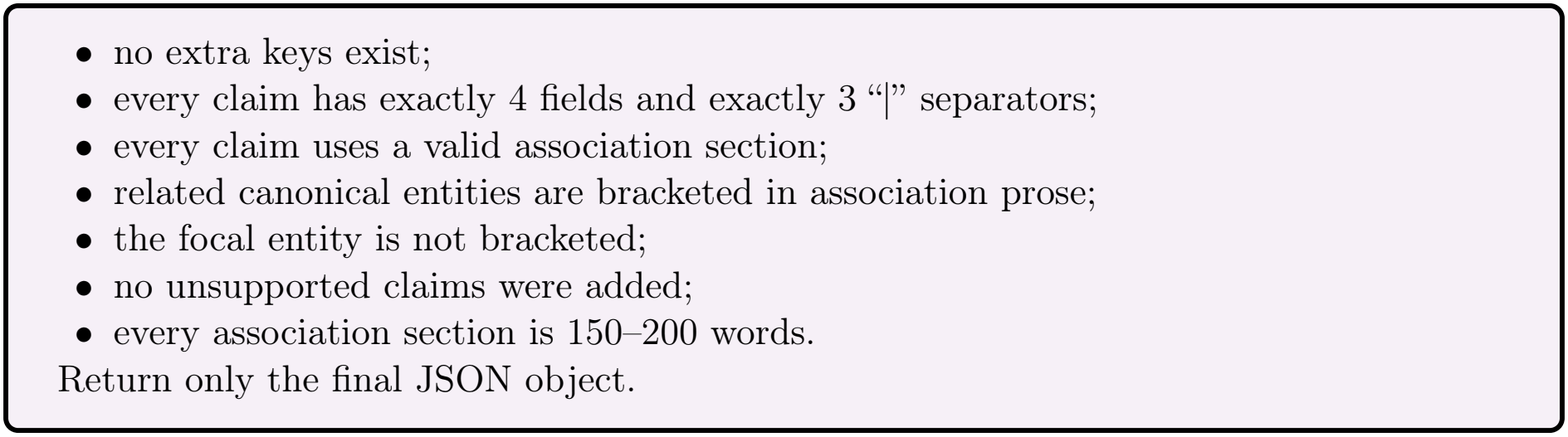
System prompt used for Roots refinement iterations *i*_1_–*i*_3_. The same revision instruction is shared across GPT, Claude, and DeepSeek.

**Figure B.10.**
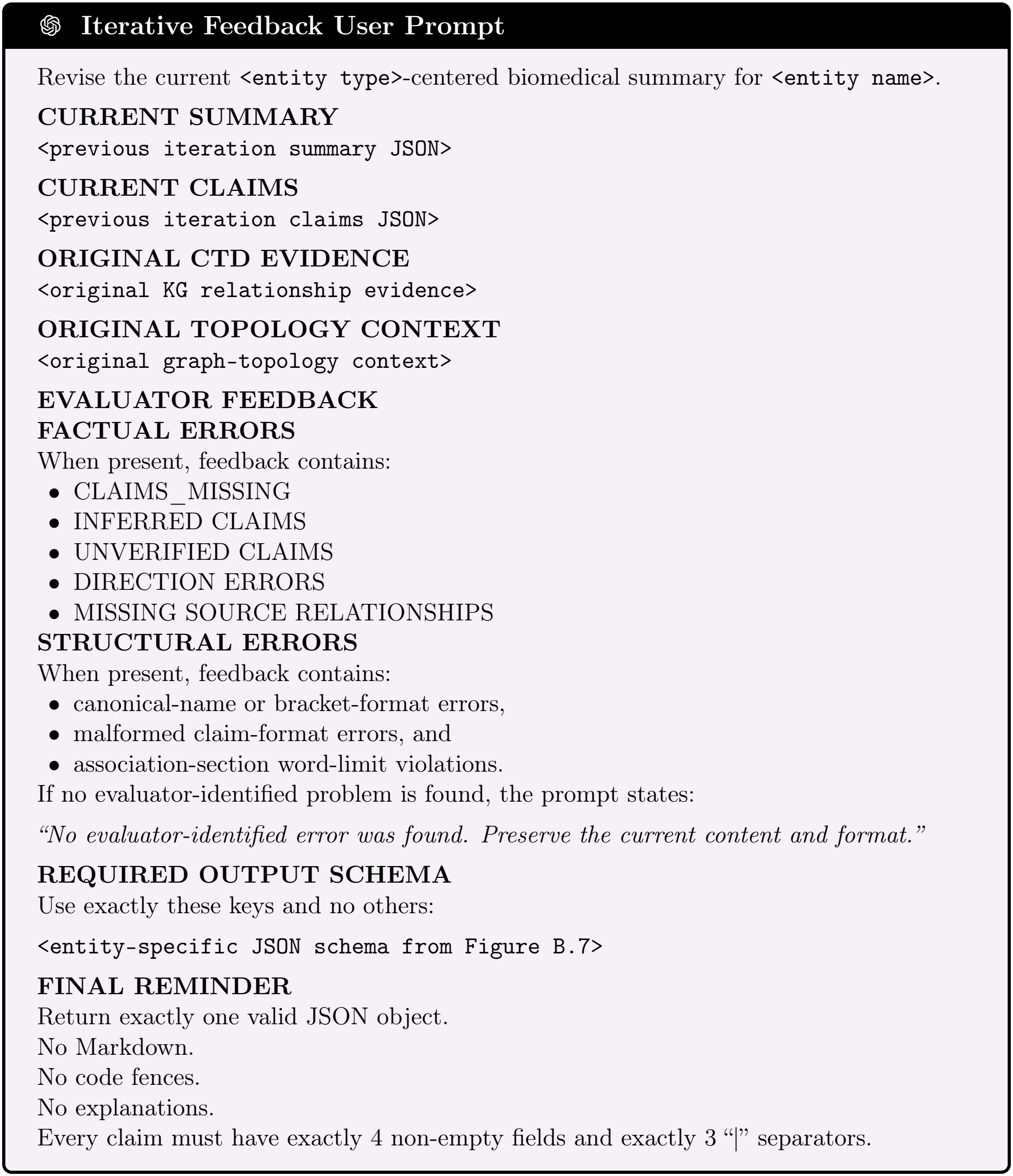
Provider-specific revision prompt used in each feedback iteration. The current model’s own previous summary and claims are combined with the original CTD evidence, original topology, and evaluator feedback. Feedback can identify inferred or unverified claims, relationship-direction errors, missing source relationships, entity-formatting errors, malformed claims, and word-limit violations.

## Appendix C. Output Examples

**Figure C.1.**
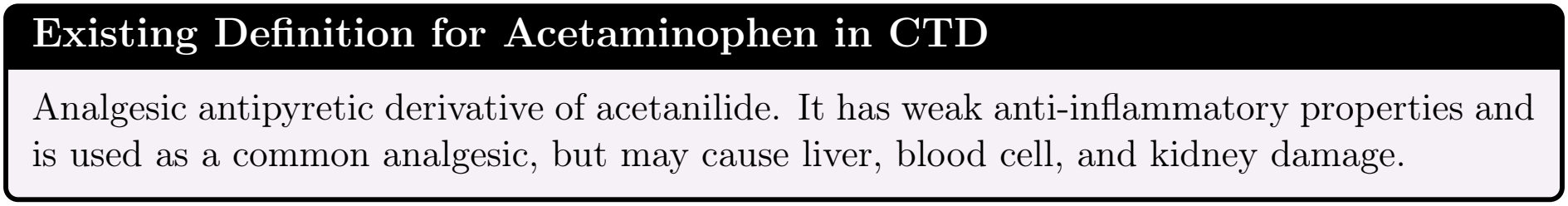
CTD’s definition of acetaminophen, which is the MeSH definition.

**Figure C.2.**
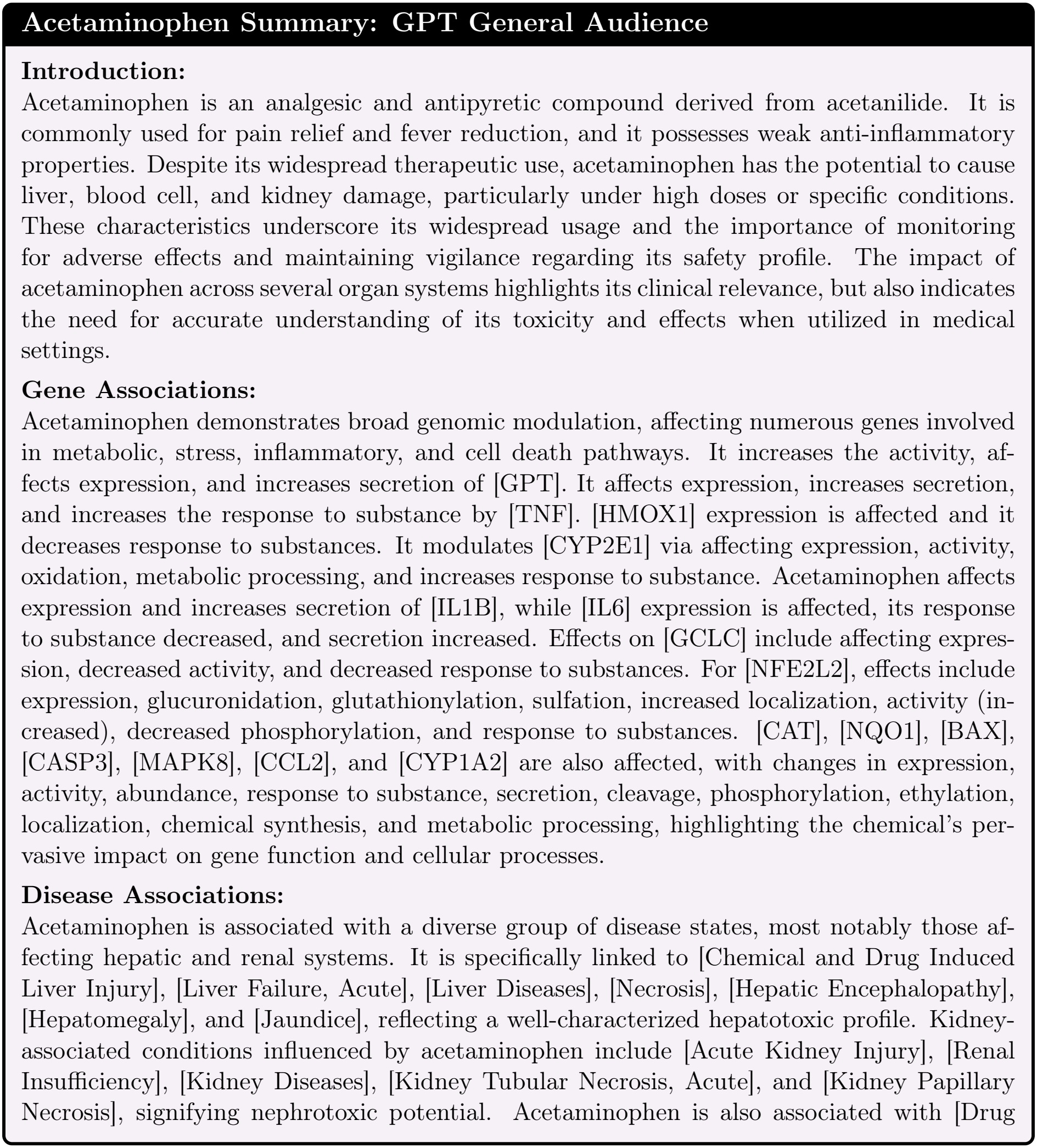
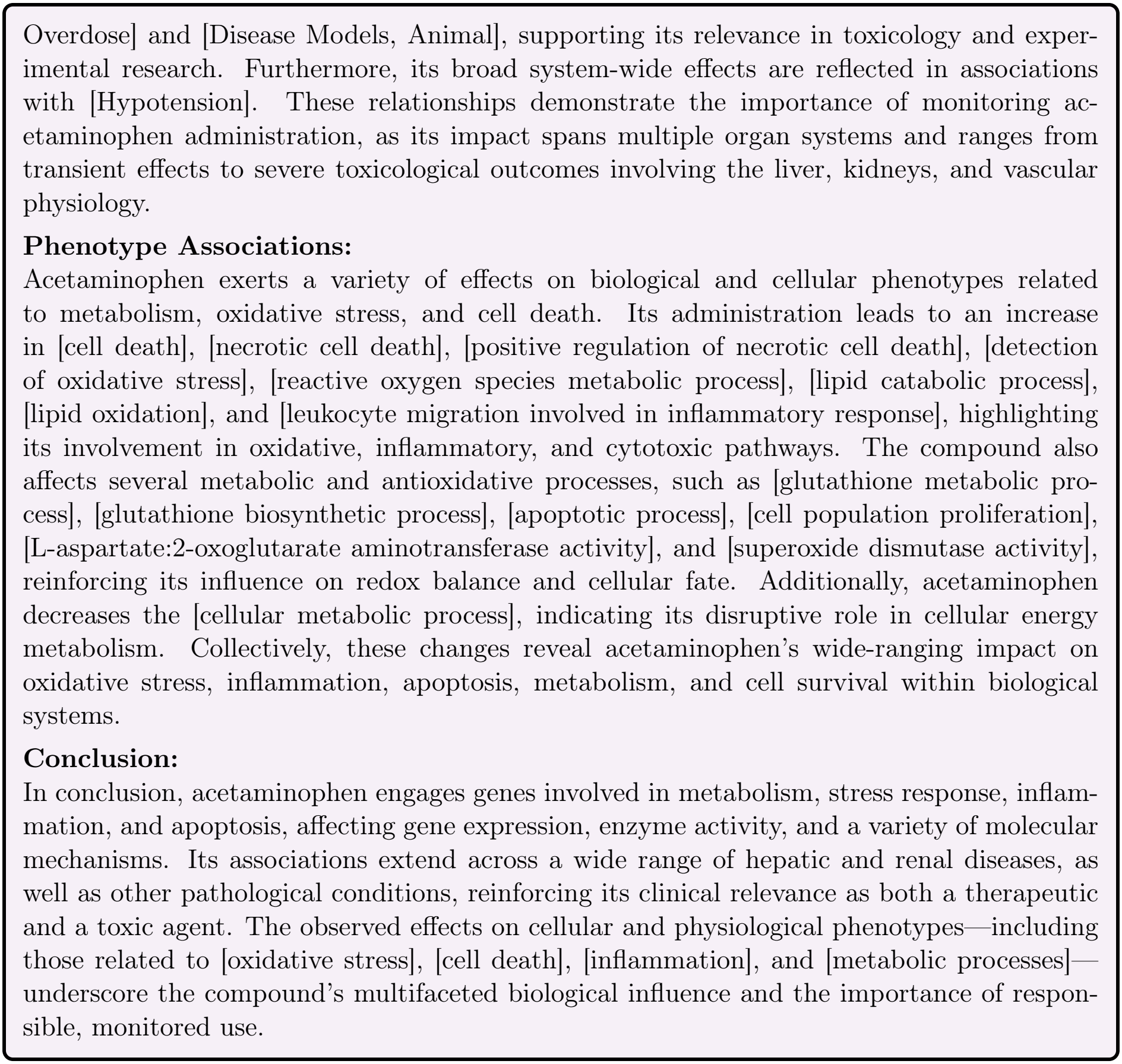
Example final-iteration Roots summary generated by GPT for a general audience. In addition to introducing acetaminophen, the summary integrates CTD-curated gene, disease, and phenotype relationships and preserves canonical entity names in brackets. Descriptive context is derived from the supplied external enrichment, and gene, disease, and phenotype associations are sourced from CTD-curated relationships.

**Figure C.3.**
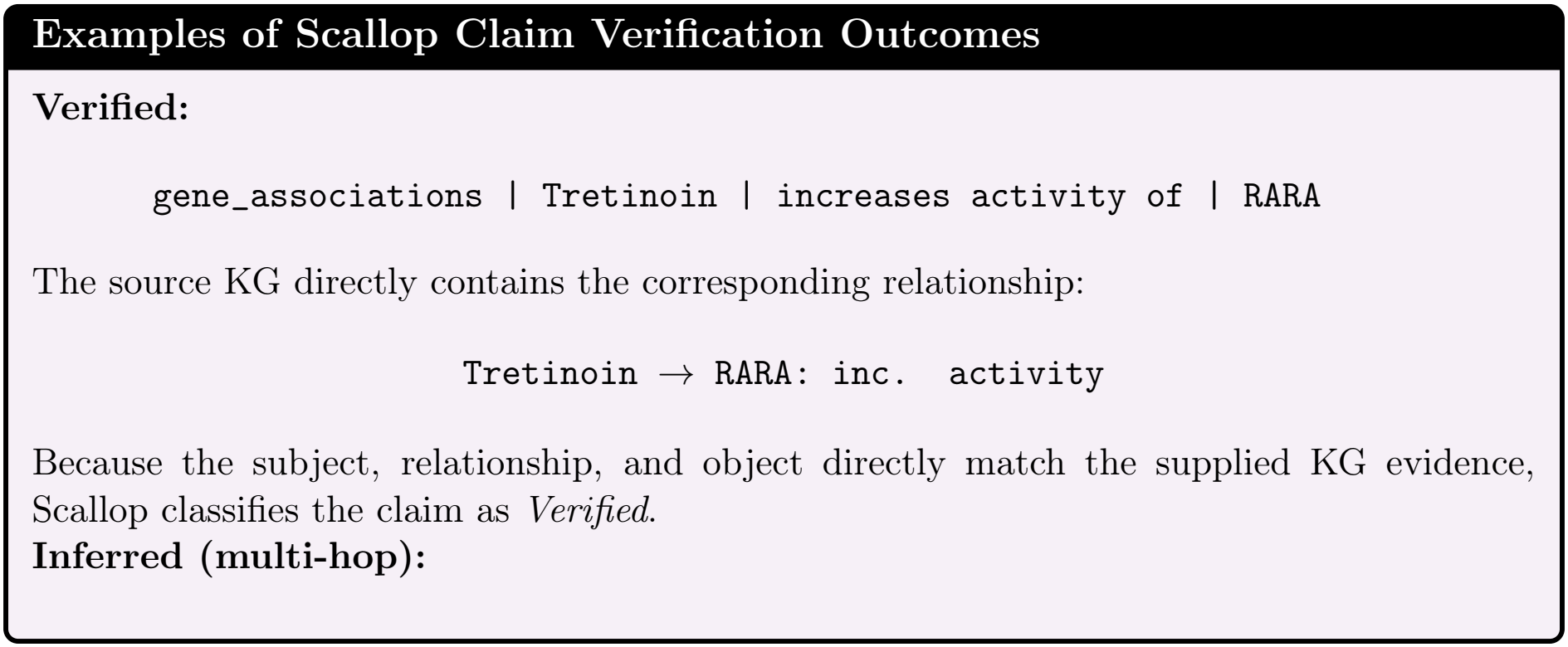
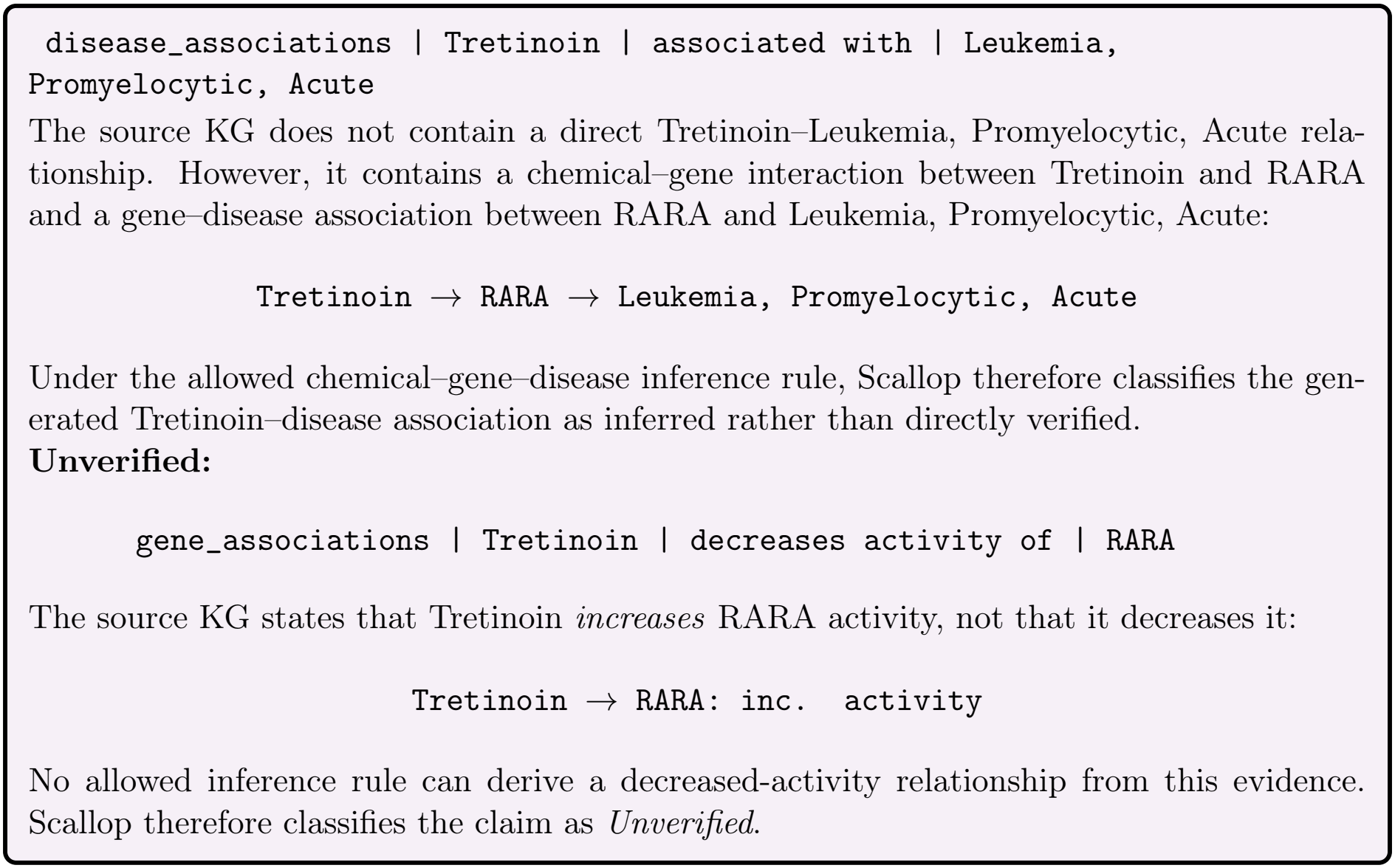
Examples of Scallop’s three claim-verification outcomes. Verified claims directly match a supplied KG relationship, inferred claims are supported through an allowed inference rule, and unverified claims are not supported by the source KG.

## Appendix D. Additional Figures

**Figure D.1.**
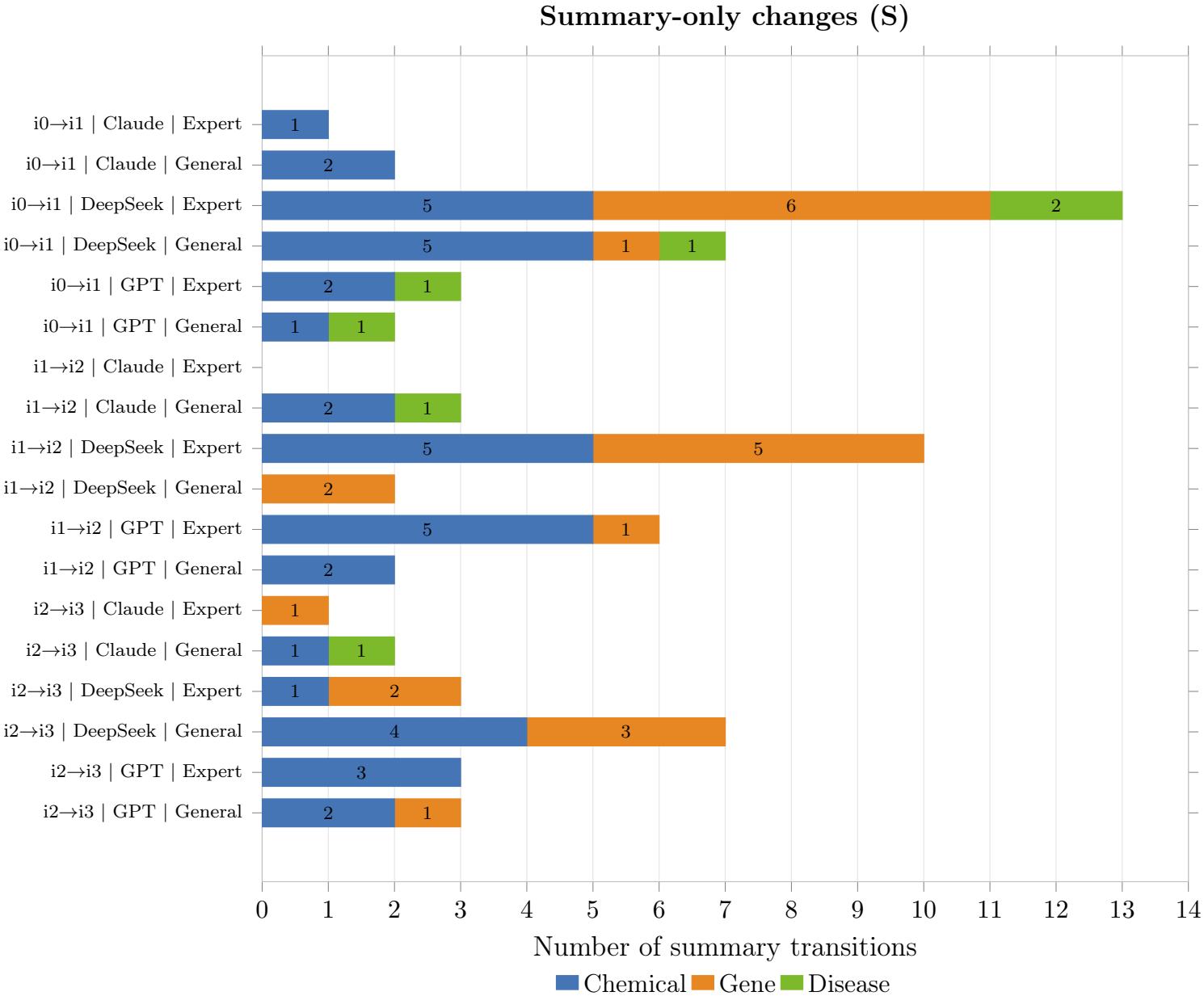
Summary-only changes across iterations, where association prose changes but the structured claim set remains unchanged.

**Figure D.2.**
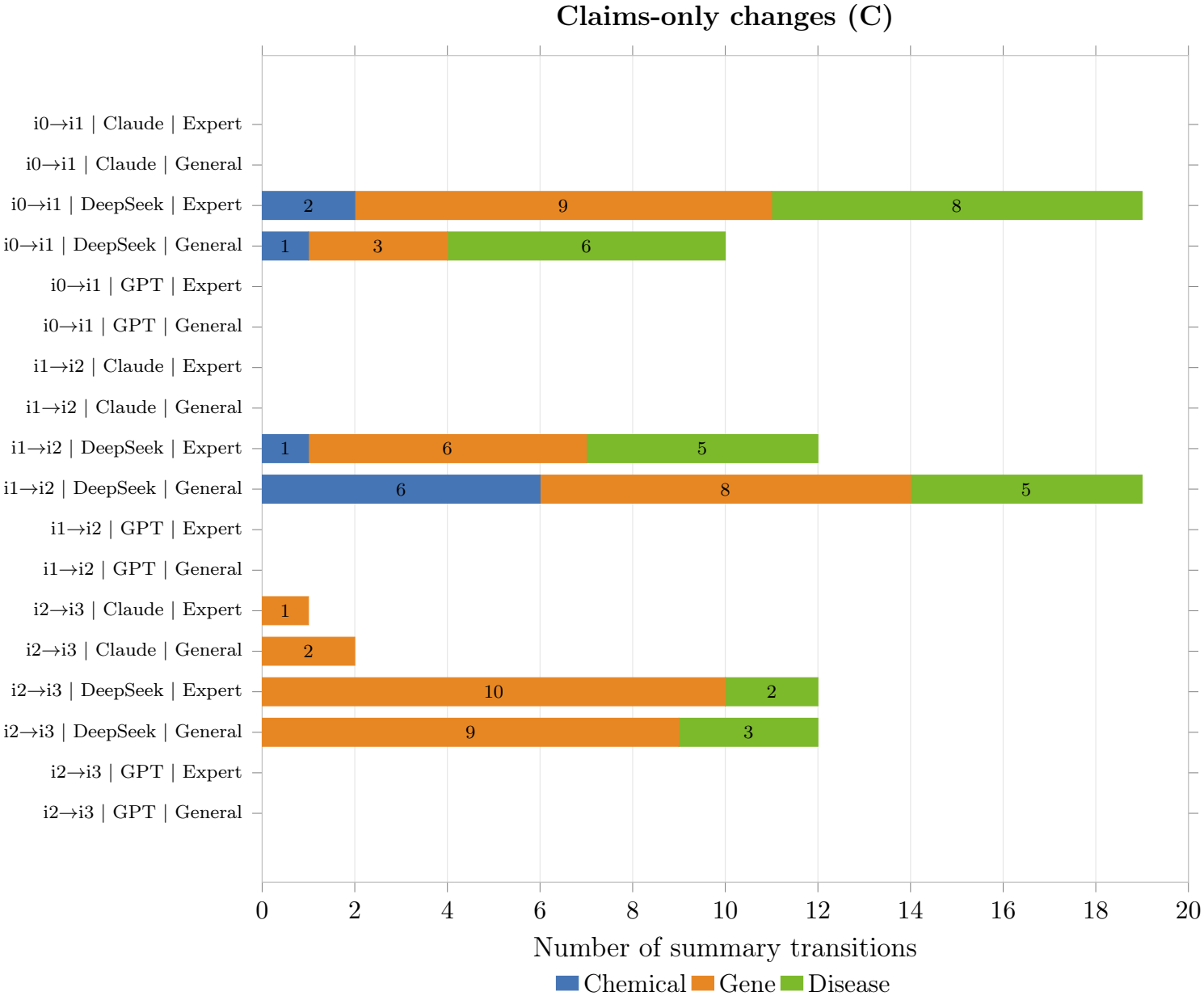
Claims-only changes across iterations, where the structured claim set changes but the association prose remains unchanged.

## Appendix E. Example of Evidence-Guided Refinement

The following example (Figure E.1) illustrates how refinement can recover a relationship that was omitted from an initial summary.

**Figure E.1.**
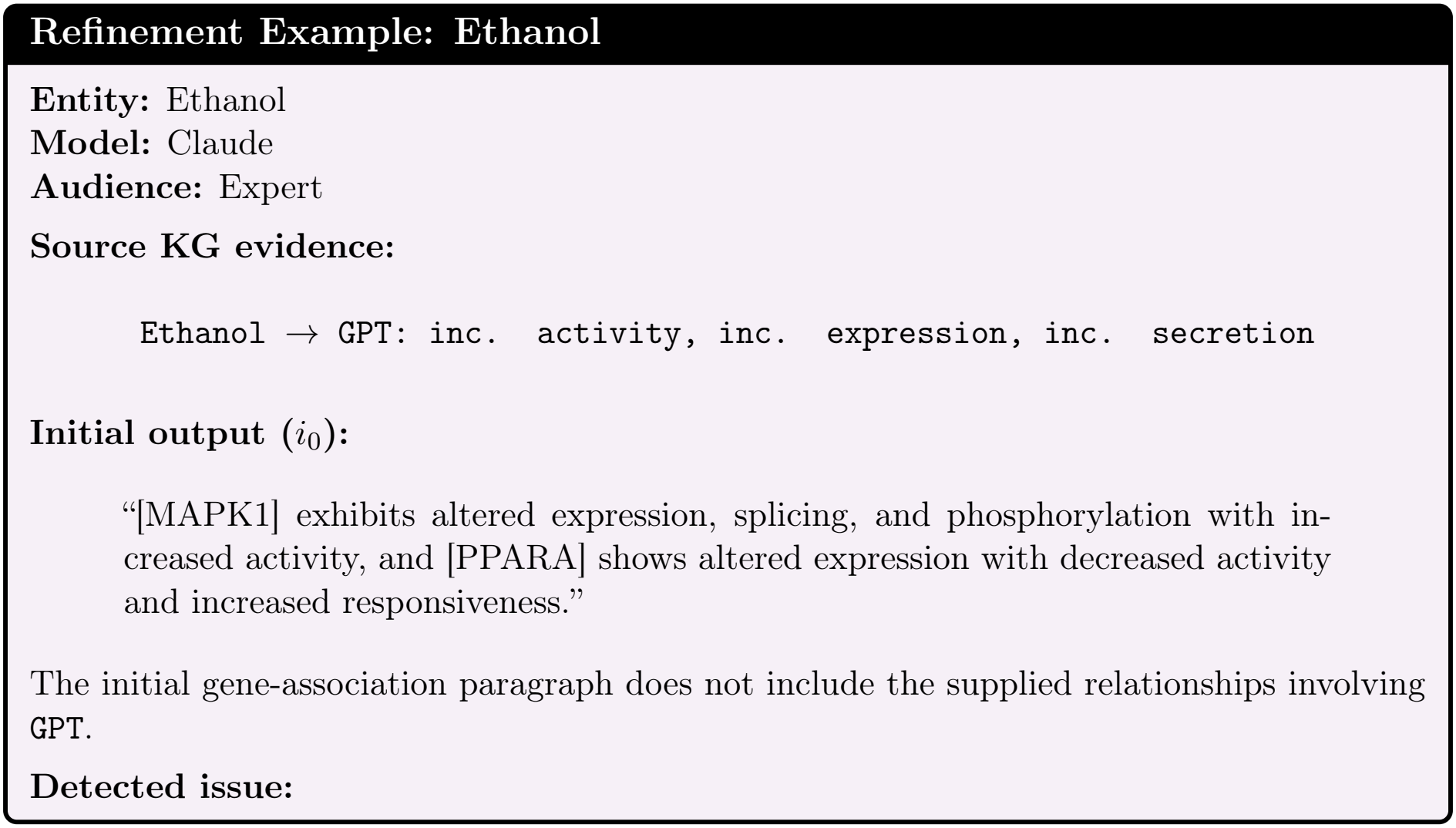
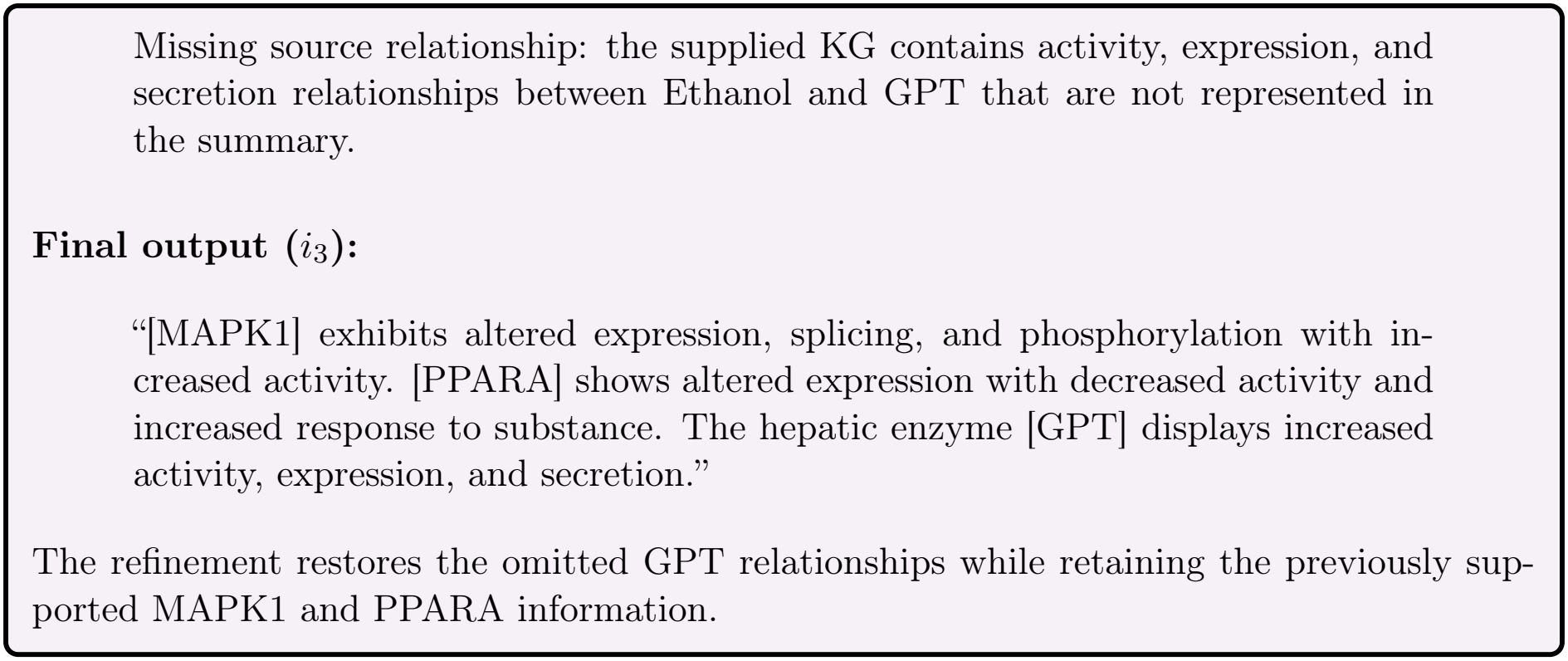
Example of evidence-guided refinement in which an initially omitted Ethanol–GPT relationship is recovered in the final summary.

## Appendix F. Model Cost and Runtime

Table F.1 reports token usage, generation time, and estimated API cost for all iterations. Runtime values are measured directly from the API calls recorded in the experiment file. API costs are estimated from the recorded input and output token counts using the corresponding provider pricing.

**Table F.1:** Average token usage (input, output, total), runtime (mean and median), and estimated API cost across Roots refinement iterations. Token values are averages per generated summary.

| **Iteration** | **Model** | **Input** | **Output** | **Total** | **Mean Time (s)** | **Median Time (s)** | **Avg Cost/Summary** |
|---|---|---|---|---|---|---|---|
| *i*<sub>0</sub> | GPT-4.1 | 1,808 | 1,543 | 3,351 | 7.79 | 7.24 | \$0.0160 |
|  | Claude-Haiku-4.5 | 2,120 | 1,722 | 3,842 | 13.67 | 12.92 | \$0.0107 |
|  | DeepSeek-V4-Flash | 1,791 | 1,745 | 3,536 | 6.72 | 6.57 | \$0.0013–\$0.0026 |
| *i*<sub>1</sub> | GPT-4.1 | 3,893 | 1,647 | 5,540 | 10.41 | 9.14 | \$0.0210 |
|  | Claude-Haiku-4.5 | 4,371 | 1,844 | 6,216 | 14.82 | 13.77 | \$0.0136 |
|  | DeepSeek-V4-Flash | 4,073 | 1,831 | 5,904 | 6.64 | 5.93 | \$0.0017–\$0.0034 |
| *i*<sub>2</sub> | GPT-4.1 | 3,548 | 1,680 | 5,228 | 10.85 | 9.15 | \$0.0205 |
|  | Claude-Haiku-4.5 | 4,123 | 1,894 | 6,016 | 14.58 | 14.03 | \$0.0136 |
|  | DeepSeek-V4-Flash | 3,917 | 1,870 | 5,787 | 6.32 | 6.11 | \$0.0017–\$0.0034 |
| *i*<sub>3</sub> | GPT-4.1 | 3,564 | 1,699 | 5,263 | 12.88 | 10.99 | \$0.0207 |
|  | Claude-Haiku-4.5 | 4,187 | 1,920 | 6,106 | 14.08 | 12.74 | \$0.0138 |
|  | DeepSeek-V4-Flash | 3,896 | 1,893 | 5,788 | 6.25 | 5.88 | \$0.0017–\$0.0034 |
| *i*<sub>0</sub>–*i*<sub>3</sub> | GPT-4.1 | 12,813 | 6,569 | 19,382 | 41.92 | – | \$0.0782 |
|  | Claude-Haiku-4.5 | 14,801 | 7,380 | 22,181 | 57.15 | – | \$0.0517 |
|  | DeepSeek-V4-Flash | 13,676 | 7,338 | 21,014 | 25.93 | – | \$0.0065–\$0.0129 |

For GPT-4.1, cost is estimated using $2 per million input tokens and $8 per million output tokens. For Claude-Haiku-4.5, cost is estimated using $1 per million input tokens and $5 per million output tokens. DeepSeek cost is shown as a range using cache-miss off-peak and peak pricing.

These results show that iterative refinement increases computational cost primarily by expanding the input context after *i*_0_, as later iterations include the previous summary, structured claims, source evidence, and evaluator feedback. Output-token usage remains comparatively stable across iterations. GPT has the highest cumulative estimated API cost despite using fewer total tokens than Claude because of its higher token pricing.

Overall, the results highlight a deployment trade-off between model cost and latency: all three models achieve strong final CS and QS, but DeepSeek offers substantially lower computational cost for large-scale summarization.

## Notes

https://github.com/sanjucheerla/ROOTS

### Competing Interest Statement

The authors have declared no competing interest.

